# A conserved thylakoid protein promotes chloroplast ATP synthase assembly in green algae and land plants

**DOI:** 10.64898/2026.12.17.774840

**Authors:** Viviana Pasch, Bennet Reiter, Lea Rosenhammer, Serena Schwenkert, Eslam Abdel-Salam, Konomi Fujimura-Kamada, Jun Minagawa, Dario Leister, Thilo Rühle

**Author notes:** The author responsible for distribution of materials integral to the findings presented in this article in accordance with the policy described in the Instructions for Authors (www.plantcell.org) is: Thilo Rühle.

## Abstract

Chloroplast ATP synthase uses the light-driven proton motive force to produce ATP, but how its catalytic cF_1_ and membrane-embedded cFₒ sectors assemble remains incompletely understood.

Here, we identify PLASTID ASSEMBLY FACTOR FOR F-TYPE ATP SYNTHASE 1 (PAFF1), an integral thylakoid protein with a domain conserved from cyanobacteria to land plants. In *Arabidopsis thaliana*, PAFF1 deficiency preferentially depleted ATP synthase, reduced thylakoid proton conductivity, and increased nonphotochemical quenching. Native-complex analyses identified a thylakoid-associated cF_1_ intermediate that persisted in the cFₒ assembly mutant *cgl160* and in *PAFF1* knockdowns despite reduced holocomplex abundance. In *PAFF1* knockdowns, stromal cF_1_ reached approximately five times wild-type levels, consistent with impaired incorporation of assembled cF_1_ into the holocomplex. Interaction assays and structural models suggest that PAFF1 facilitates incorporation of subunit cFₒ-a into cFₒ, thereby promoting subsequent joining of cF_1_ to the membrane sector. In *Chlamydomonas reinhardtii*, *PAFF1* disruption preferentially depleted ATP synthase and impaired growth and photosynthetic performance. Two independent complemented strains restored ATP synthase accumulation and largely rescued the physiological defects.

Together, these findings identify PAFF1 as a cFₒ assembly factor and establish a conserved requirement for PAFF1 in chloroplast ATP synthase biogenesis in green algae and land plants.

**One-sentence summary:** PAFF1 promotes chloroplast ATP synthase assembly in green algae and land plants.

## Introduction

The photosynthetic light reactions generate ATP and NADPH to support carbon assimilation and diverse chloroplast processes. ATP production is driven by the proton motive force (*pmf*) established across the thylakoid membrane by photosynthetic electron transport and harnessed by chloroplast ATP synthase (Johnson, 2025). Like other F-type ATP synthases, the chloroplast enzyme is a rotary motor built from two sectors (Kühlbrandt, 2019; Courbon and Rubinstein, 2022). The membrane-integral cF_o_ sector conducts protons, whereas the stromally exposed cF_1_ sector contains the catalytic nucleotide-binding sites. In oxygenic phototrophs, nine different subunits constitute a complex with an overall composition of α_3_β_3_γδεabb′c_13-15_ (Pogoryelov et al., 2007; Hahn et al., 2018; Yang et al., 2020). A proton pathway formed jointly by cF_o_-a and the c-ring drives rotation of the ring and the attached γ/ε central stalk. Rotation of γ within the α_3_β_3_ head successively changes the conformations of the three catalytic β subunits. The peripheral stalk, formed by cF_o_-b, cF_o_-b′, and cF_1_-δ, holds the catalytic head stationary relative to the membrane sector. Only when these components are correctly assembled can proton translocation through cF_o_ be converted into ATP synthesis at the catalytic sites of cF_1_.

Constructing this enzyme presents a particular challenge in chloroplasts because its subunits originate from two genetic compartments. In land plants, six ATP synthase subunits (AtpA/α, AtpB/β, AtpE/ε, AtpI/a, AtpF/b, and AtpH/c) are encoded by the plastid genome, whereas three (AtpC/γ, AtpD/δ, and AtpG/b′) are encoded in the nucleus and must be synthesized in the cytosol and imported into the organelle (Westhoff et al., 1985; Hennig and Herrmann, 1986; Herrmann et al., 1993). As it also accounts for other thylakoid complexes, ATP synthase biogenesis must therefore coordinate plastid gene expression with cytosolic translation, chloroplast import, protein folding, and thylakoid membrane insertion (Jarvis and López-Juez, 2013; Sun and Jarvis, 2023). Assembly must also limit the potentially harmful activities of incomplete complexes. A membrane intermediate that permits uncontrolled proton flux would dissipate the energy stored by photosynthetic electron transport, whereas an uncoupled cF_1_ sector could consume ATP. These constraints are valid for all F-type ATP synthase assembly processes and favor a pathway in which stable modules are formed separately and joined only after they have acquired the appropriate composition (Deckers-Hebestreit, 2013; Rühle and Leister, 2015; He et al., 2026).

Biochemical and genetic studies support such a modular assembly pathway for chloroplast ATP synthases. In vitro reconstitution experiments indicate that cF_1_ assembly begins with the chaperone-assisted association of α- and β-subunits (Chen and Jagendorf, 1994). Auxiliary factors subsequently promote incorporation of the central stalk and formation of the complete cF_1_ module. CGLD11/BFA3 associates with cF_1_-β and has been proposed to stabilize an early α/β assembly state (Grahl et al., 2016; Zhang et al., 2016), PAB promotes incorporation of cF_1_-γ (Mao et al., 2015), and BFA1 supports the formation of a higher-order cF_1_ module (Zhang et al., 2018). A cF_1_ assembly intermediate has been detected in the chloroplast stroma, indicating that formation of the catalytic sector and its engagement with the membrane are separable events (Zhang et al., 2020; Reiter et al., 2023).

By contrast, the sequence of reactions that produces cF_o_ remains less well resolved. The low abundance and short lifetime of its assembly intermediates have made this part of the pathway particularly difficult to dissect (Schöttler et al., 2015). Identifying proteins that associate transiently with these intermediates is therefore essential for understanding cF_o_ assembly. One such factor is the integral membrane protein CGL160, whose Atp1/UncI-related region promotes c-ring formation. Its green-lineage-specific N-terminal region subsequently recruits cF_1_ to a membrane-bound assembly intermediate (Rühle et al., 2014; Fristedt et al., 2015; Reiter et al., 2023). These findings identify CGL160 as a molecular connector between an early cF_o_ module and cF_1_ recruitment, but additional factors required for membrane-sector maturation and holocomplex formation remain largely unknown.

The unicellular green alga *Chlamydomonas reinhardtii* has long served as a model for investigating chloroplast ATP synthase formation. Its enzyme comprises the same nine subunit types as the land-plant complex, and early studies of mutants deficient in individual structural subunits revealed interdependence among subunit synthesis, stability, membrane association, and holocomplex accumulation (Lemaire and Wollman, 1989a; Lemaire and Wollman, 1989b). Despite structural conservation of the chloroplast ATP synthase, the underlying genetic organization and regulation differ. In Chlamydomonas, *atp* genes are dispersed across the chloroplast genome rather than organized into the two principal operons characteristic of land plants (Woessner et al., 1987). Moreover, the nucleus-encoded factors controlling chloroplast ATP synthase gene expression are predominantly octotricopeptide repeat proteins in Chlamydomonas, whereas pentatricopeptide repeat proteins predominate in land plants (Rühle et al., 2024). By contrast, most known factors that act directly in ATP synthase assembly have homologs in both chlorophyte algae and land plants, indicating that the core assembly machinery has been conserved despite the diversification of plastid gene organization and expression (Rühle et al., 2024).

Here, we identify PLASTID ASSEMBLY FACTOR FOR F-TYPE ATP SYNTHASE 1 (PAFF1) as a second integral thylakoid factor involved in cFₒ assembly, alongside CGL160. By combining genetic, physiological, biochemical, transcriptomic, and proteomic analyses in *Arabidopsis thaliana*, we show that PAFF1 is required for efficient ATP synthase assembly. Our data support a model in which PAFF1 facilitates the incorporation of subunit cF_o_-a into cF_o_, thereby promoting subsequent joining of cF_1_ to cFₒ. Functional studies in Chlamydomonas show that the requirement for PAFF1 in ATP synthase biogenesis is conserved across the green lineage.

## Methods

### Plant material and growth conditions

*Arabidopsis thaliana* accession Columbia-0 (Col-0) was used as the wild type and the chloroplast ATP synthase assembly mutants *cgl160-1* (SALK_057229) and *cgld11-1* (SALK_019326C) were included as controls (Rühle et al., 2014; Fristedt et al., 2015; Grahl et al., 2016; Zhang et al., 2016; Reiter et al., 2023). For clarity, *cgl160-1* and *cgld11-1* are abbreviated as *cgl160* and *cgld11*, respectively. The T-DNA insertion line *paff1-1* (SALK_151651C) was obtained from the SALK collection (Alonso et al., 2003). Unless stated otherwise, plants were cultivated on A210 or VM4 soil at 22 °C during the light period and 18 °C during the dark period under a 12-h-light/12-h-dark photoperiod and an irradiance of 80-120 µmol photons m^-2^ s^-1^. For the growth comparison, rosette fresh weight was determined 4 weeks after germination. Additional phenotyping used 8-h-light/16-h-dark or 16-h-light/8-h-dark photoperiods, a 12-h photoperiod at 1,000 µmol photons m^-2^ s^-1^, or a fluctuating-light regime alternating 5 min at 50 µmol photons m^-2^ s^-1^ with 1 min at 500 µmol photons m^-2^ s^-1^. Plants were supplied with Osmocote Plus fertilizer when required.

*Chlamydomonas reinhardtii* CC-125 (137c, mating type +) was used as the wild type, and CC-1185 (FUD50; *atpB*) served as an ATP synthase-deficient reference strain (Woessner et al., 1987; Lemaire and Wollman, 1989b, c; Proschold et al., 2005). Cultures were maintained mixotrophically in Tris-acetate-phosphate (TAP) medium (Gorman and Levine, 1965) at 25 °C under 40-50 µmol photons m^-2^ s^-1^. Liquid cultures were agitated at 150 rpm, and solid medium contained 1.5% (w/v) agar. For spot assays, cultures were normalized by cell number and diluted to 2 x 10^6^, 4 x 10^5^, 8 x 10^4^, and 1.6 x 10^4^ cells mL^-1^. Aliquots of 5 µL were applied to TAP agar and grown for 4 d at 30-35 µmol photons m^-2^ s^-1^.

### Generation of Arabidopsis *paff1* lines

Three artificial microRNAs (amiRNAs) were designed with the Web MicroRNA Designer WMD3 (http://wmd3.weigelworld.org) against the exon 1/2 junction, exon 4, or 3′ untranslated region of *PAFF1* (*AT3G15110*). The corresponding amiRNA sequences were TAGATCTAAATGTCAGCTCAT, TCAAATGTTGCTAGATAGCAA, and TTTATGCATAGTTGGCTACAA. For primer information, see **Supplemental Table 1**. Each sequence was introduced into the *MIR319a* precursor in pRS300 (Schwab et al., 2006), recombined through pDONR207 into pFAST-G02, and expressed from the cauliflower mosaic virus 35S promoter. Constructs were transferred to Col-0 by *Agrobacterium tumefaciens*-mediated floral dip (Clough and Bent, 1998). Transformants were selected by GFP fluorescence in the seed coat and screened for PAFF1 abundance by immunoblotting. Six lines derived from the three amiRNA constructs were characterized. The lines *paff1-amiR 3.1* and *paff1-amiR 3.2* were used for the detailed biochemical analyses.

Two additional alleles were generated using the CRISPR/Cas9 vector system pHEE401E, in which Cas9 is controlled by the egg cell-specific EC1.2 promoter and guide RNAs by the U6-26 promoter (Wang et al., 2015). Guide sequences GCGTTTAGCGCGCCGTCGAA and GACGACGTAGGAAGCTCAAT targeted exon 1 of *PAFF1* and were selected using CRISPOR and CCTop (Stemmer et al., 2015; Concordet and Haeussler, 2018). Following floral-dip transformation, homozygous edited plants were identified by locus-specific PCR and Sanger sequencing. Two independently recovered lines, *paff1-crispr 1* and *paff1-crispr 2*, lacked detectable PAFF1 protein and were retained for analysis. Oligonucleotides used for cloning and genotyping are listed in **Supplemental Table 1**.

### Generation and complementation of Chlamydomonas *crpaff1*

*CrPAFF1* (*Cre03.g167400*) was disrupted in CC-125 with a Cas9 ribonucleoprotein and the exon 1 guide TCACAAAACTCGATAATGAG, using the strategy of Greiner et al. (2017). Cas9-guide RNA complexes were combined with a double-stranded FLAGv2 donor carrying stop codons in all six reading frames and an *AphVII* selection fragment. For each electroporation, 4 x 10^6^ cells were incubated in MAX Efficiency Transformation Reagent for Algae (Invitrogen, Thermo Fisher Scientific, Waltham, MA, USA) containing 40 mM sucrose and pulsed in a NEPA21 electroporator (Nepa Gene, Ichikawa, Chiba, Japan). The poring pulse was 300 V for 8 ms with 40% decay, five transfer pulses were applied at 20 V for 50 ms with 40% decay and alternating polarity. Cells recovered for 20-24 h at 22 °C under <20 µmol photons m^-2^ s^-1^ before selection on TAP agar containing 10 µg mL^-1^ hygromycin.

Approximately 150 resistant colonies were screened by PCR using locus- and FLAGv2-specific primers. One strain contained the stop cassette, together with plasmid-derived sequence, within the first third of exon 1. The insertion boundaries were determined by sequencing. This strain was crossed once to CC-125 of the opposite mating type by the random-progeny method. Gametes were induced for at least 4 h in GAM medium (0.1 g Na_3_C_6_H_5_O_7_ x 2 H_2_O, 0.2 g CH_3_COONa x 3 H_2_O, 0.2 mL freshly prepared 1% FeCl_3_ x 6 H_2_O, 0.04 mL 10% CaCl_2_ x 2 H_2_O, 0.2 mL 30% MgSO_4_ x 7 H_2_O, 0.2 mL 10% KH_2_PO_4_, 0.2 mL 10% K_2_HPO_4_, 0.2 mL trace element M (0.25 g H_3_BO_3_, 0.25 g ZnSO_4_ x 7 H_2_O, 0.06 g MnSO_4_ x H_2_O, 0.05 g CoCl_2_ x 6 H_2_O, 0.05 g Na_2_MoO_4_ x 2 H_2_O, 0.016 g CuSO_4_, ddH_2_O to 250 mL), mixed, and allowed to mature for 6 d before haploid progeny were recovered on TAP agar. Progeny were selected on TAP agar, genotyped for the edited locus and mating type, and one F1 isolate, designated *crpaff1*, was used in subsequent experiments.

For genetic rescue, *crpaff1* cells were electroporated with 200 ng of linearized pLM005-*Cre03.g167400*-Venus-3xFLAG (Wang et al., 2023) using the pulse program described above. After overnight recovery, cells were selected on TAP agar containing 10 µg mL^-1^ paromomycin. The transformants were tested for restoration of the effective PSII quantum yield, Y(II), and expression of *CrPAFF1-Venus-3xFLAG* was verified using an anti-GFP antibody (A-6455, Invitrogen, Thermo Fisher Scientific, Waltham, MA, USA). Two independent complemented strains, *oeCrPAFF1 1* and *oeCrPAFF1 2*, were used for physiological and biochemical analyses.

### PAFF1-eGFP localization

The Arabidopsis *PAFF1* coding sequence was recombined into pB7FWG2 to place eGFP at the PAFF1 C-terminus under control of the cauliflower mosaic virus 35S promoter (Karimi et al., 2002). The construct was introduced into Col-0 by floral dip, and accumulation of the fusion protein was confirmed by immunoblotting. Mesophyll protoplasts were prepared from leaves of 3- to 5-week-old plants essentially as described by Rühle et al. (2014). Leaf strips were digested for 3-4 h in 10 mg mL^-1^ cellulase and 2.6 mg mL^-1^ macerozyme, and intact protoplasts were recovered by low-speed centrifugation (50 x *g*) through a sucrose-mannitol interface. eGFP fluorescence and chlorophyll autofluorescence were acquired with a Leica STELLARIS 5 confocal microscope (Leica Microsystems, Wetzlar, Germany).

### Chlorophyll *a* fluorescence yield and electrochromic-shift measurements

Chlorophyll *a* fluorescence yield in intact plants was recorded with a Hexagon Imaging-PAM system (Heinz Walz GmbH, Effeltrich, Germany) after 20-30 min in darkness. Maximum PSII quantum yield (Fv/Fm), effective PSII quantum yield [Y(II)], regulated energy dissipation [Y(NPQ)], and nonregulated energy dissipation [Y(NO)] were calculated according to Klughammer and Schreiber (2008). Light-response induction was followed for 10 min. The values in Figure 4 were taken after 360 s at 72 µmol photons m^-2^ s^-1^.

For Chlamydomonas, independently grown TAP cultures were adjusted to an absorbance at 680 nm of 0.35-0.45, collected by centrifugation, and transferred to high-salt minimal medium (Sueoka, 1960). Cells were acclimated for 2 h at 35 µmol photons m^-2^ s^-1^ with agitation and then dark-adapted for 20 min. Fluorescence induction was measured with the Imaging-PAM system. Fv/Fm was determined after dark adaptation, and Y(II) was quantified after 6 min at 43 µmol photons m^-2^ s^-1^.

Electrochromic-shift measurements were performed at 23 °C under ambient CO_2_ with a Dual-PAM-100 (Heinz Walz GmbH, Effeltrich, Germany) equipped with a P515/535 module (Klughammer et al., 2013). Detached leaves from independently grown 4-week-old short-day plants were illuminated for at least 10 min with red light at 129 µmol photons m^-2^ s^-1^. Dark-interval relaxation kinetics were recorded as described by Cruz et al. (2001) and Kanazawa and Kramer (2002). The total electrochromic-shift amplitude, ECS_t_, was normalized to the signal induced by a single-turnover saturating pulse after 4 min in darkness and used as an estimate of proton motive force. Thylakoid proton conductivity, g_H+_, was calculated as the reciprocal of the time constant obtained by fitting a single exponential to the average of five 2-s dark intervals separated by 30 s of illumination.

### Preparation of protein extracts and thylakoid membranes

For total leaf extracts, 10-60 mg of tissue from 3- to 5-week-old plants was homogenized to 0.1 mg fresh weight µL^-1^ in 100 mM Tris-HCl, pH 6.8, 8% (w/v) SDS, 24% (w/v) glycerol, 0.02% (w/v) bromophenol blue, and 50 mM dithiothreitol (DTT). Extracts were heated for 5 min at 70 °C and clarified at 16,000 x *g* for 15 min. Protein samples corresponding to 2 mg fresh weight was loaded per lane. For Chlamydomonas, cells equivalent to 10 µg chlorophyll were pelleted and extracted for 1 h at room temperature in 100 µL of the same buffer without bromophenol blue. Samples equivalent to 2 µg chlorophyll were analyzed. Chlorophyll in algal cultures was measured after methanol extraction according to Porra et al. (1989).

For Arabidopsis thylakoids, leaves pooled from five to six 4-week-old plants constituted one preparation. Tissue was homogenized in ice-cold 0.4 M sorbitol, 0.1 M Tricine, pH 7.8, 5 mM MgCl_2_, 0.2 mM phenylmethylsulfonyl fluoride, 5 mM 6-aminocaproic acid, and 1.3 mM benzamidine. After filtration and centrifugation at 4,000 rpm for 4 min, chloroplasts were osmotically lysed for 10 min in 20 mM HEPES, pH 7.5, 2.5 mM MgCl_2_, and the same protease inhibitors. Membranes were collected by centrifugation at 10,000 rpm for 10 min and resuspended in lysis buffer. Chlorophyll was quantified in 80% (v/v) acetone from absorbance at 647, 664, and 750 nm.

### Immunoblot analysis and antibody production

Proteins were resolved by 10% Tris-Tricine SDS-PAGE (Schägger, 2006) and transferred to 0.45 µm PVDF membranes by semi-dry blotting. Membranes were stained with Coomassie Brilliant Blue G-250 to assess loading, destained in methanol, and blocked in Tris-buffered saline containing 0.1% (v/v) Tween 20 and 3% (w/v) nonfat milk. Primary antibodies were applied overnight at 4 °C and horseradish peroxidase-conjugated secondary antibodies for 2-3 h at room temperature. Signals were developed by enhanced chemiluminescence and recorded with a Fusion FX7 imaging system (Vilber Lourmat, Collégien, France). Band intensities were measured with Bio-ID v15.08d (Vilber Lourmat, Collégien, France). Exposures within the linear range established with wild-type dilution series were quantified. Antibody sources, antigens, and working dilutions are reported in **Supplemental Table 2**.

A rabbit antiserum was raised against a recombinant 6xHis-tagged fragment comprising residues 42-151 of Arabidopsis PAFF1. The corresponding coding sequence was inserted into pET151 and expressed in BL21 *Escherichia coli*. The resulting 6xHis-PAFF1_42-151_ fragment was isolated by Ni-NTA affinity chromatography according to the manufacturer’s protocol (Macherey-Nagel, Düren, Germany). To enrich PAFF1-specific antibodies and minimize cross-reactivity, the same fragment was fused to maltose-binding protein (MBP) using the pMAL-c5X vector system (New England Biolabs, Ipswich, MA, USA). Following expression in *E. coli*, MBP-PAFF1_42-151_ was recovered on amylose resin according to the manufacturer’s instructions (New England Biolabs, Ipswich, MA, USA) and immobilized for affinity purification of the antiserum (Pineda, Berlin, Germany). The purified antibody was diluted 1:500 for immunoblot analysis or coupled to Protein A magnetic beads for co-immunoprecipitation.

### Membrane extraction and thylakoid subfractionation

To test membrane association, wild-type thylakoids were adjusted to 0.5 µg chlorophyll µL^-1^ in 50 mM HEPES-KOH, pH 7.5, and incubated for 30 min on ice without additive or with 2 M NaCl, 0.1 M Na_2_CO_3_, 1 M CaCl_2_, 0.1 M NaOH, or 6 M urea. Membrane and soluble fractions were separated at 16,000 x *g* for 10 min at 4 °C. Equivalent portions of each pellet and supernatant were analyzed by immunoblotting. PsaA and PsaD served as integral- and peripheral-membrane controls, respectively.

Thylakoid subdomains were isolated by differential centrifugation after digitonin treatment, with modifications to published procedures (Puthiyaveetil et al., 2014; Rolo et al., 2024). Plants for thylakoid extraction were dark-adapted for 16 h, and thylakoids corresponding to 1 mg chlorophyll were adjusted to 0.5 mg chlorophyll mL^-1^. Membranes were treated with 1% (w/v) digitonin for 5 min at 4 °C, cleared at 1,000 x *g* for 1 min, and centrifuged at 40,000 x *g* for 30 min to collect grana cores. The supernatant was centrifuged at 150,000 x *g* for 90 min, yielding a loose grana-margin pellet and a dense stroma-lamella pellet. Fractions were normalized by chlorophyll and their identities were verified with PsbC, PetA, CURT1B, and CSP41b antibodies (**Supplemental Table 2**).

### Blue-native PAGE and analysis of ATP synthase intermediates

Fresh thylakoids equivalent to 200 µg chlorophyll were suspended in 200 µL of 1.5% (w/v) digitonin, 25 mM Bis-Tris-HCl, pH 7.0, 20% (w/v) glycerol, 2.5 mM MgCl_2_, 0.2 mM phenylmethylsulfonyl fluoride, 5 mM 6-aminocaproic acid, and 1.3 mM benzamidine.

After 1 h at 4 °C, insoluble material was removed at 16,100 x *g* for 1 h. Samples corresponding to 8-12 µg chlorophyll were resolved on 5-12% blue-native polyacrylamide gradients at 200 V for approximately 2 h at 4 °C (Schagger et al., 1994). Gels intended for direct immunoblotting were incubated for 1 h in SDS-containing sample buffer without DTT before transfer. For second-dimension analysis, individual lanes were equilibrated for 1 h in sample buffer containing 50 mM DTT and placed above 10% Tris-Tricine gels.

Crude stroma was prepared from 5-week-old plants as described recently (Reiter et al., 2020; Reiter et al., 2023). Chloroplast-enriched pellets were osmotically lysed for 30 min on ice in 25 mM HEPES-KOH, pH 7.5, and 5 mM MgCl_2_. Membranes were removed at 35,000 x *g* for 30 min at 4 °C, and soluble protein was measured by the Bradford assay with BSA as the standard. Equal protein amounts were subjected to denaturing or blue-native PAGE. Native species were assigned when migration was reproduced with multiple ATP synthase antibodies and, where indicated, supported by second-dimension analysis.

### PAFF1 co-immunoprecipitation

Wild-type and *paff1-amiR 3.2* thylakoids corresponding to 600 µg chlorophyll were extracted for 1 h at 4 °C in 600 µL of 50 mM Tris-HCl, pH 7.5, 150 mM NaCl, 1 mM MgCl_2_, 5% (w/v) glycerol, 1.5% (w/v) digitonin, and 0.2 mM phenylmethylsulfonyl fluoride. Extracts were cleared at 35,000 x *g* for 30 min and incubated for 2.5 h at 4 °C with 20 µL Protein A Dynabeads (Invitrogen, Thermo Fisher Scientific, Waltham, MA, USA) that had been preloaded for at least 5 h with affinity-purified PAFF1 antibody. Beads were washed three times in buffer containing 0.075% digitonin, once in 0.03% digitonin, and once without detergent. Bound material was released for 10 min at room temperature with 100 µL of 0.1 M glycine, pH 2.0. Three independently prepared thylakoid samples per genotype were analyzed.

### Split-ubiquitin interaction assay

Protein interactions were examined with the membrane-based yeast split-ubiquitin system (Pasch et al., 2005). The Arabidopsis *PAFF1* coding sequence was inserted into pAMBV4 to generate a bait protein carrying the C-terminal ubiquitin moiety and linked transcriptional activator at the PAFF1 C-terminus (pAMBV4-PAFF1). Coding sequences for PAFF1, CGL160, and the cF_o_ subunits a (*atpI*), b (*atpF*), b′ (*atpG*), and c (*atpH*) were expressed individually from pADSL as NubG prey fusions. The oligonucleotides used to generate these constructs are listed in **Supplemental Table 1**.

Each pAMBV4-PAFF1 bait and pADSL prey combination was cotransformed into *Saccharomyces cerevisiae* strain THY.AP4 by the lithium acetate/polyethylene glycol method using heat-denatured salmon sperm DNA. Transformants were selected for approximately 2 d at 30 °C on synthetic dropout medium lacking leucine and tryptophan (SD-LT). Colonies were subsequently cultured in liquid SD-LT for 2 d at 30 °C. Cultures were diluted to an OD600 of 0.7, collected at 10,000 x *g* for 1 min, washed twice in synthetic dropout medium lacking leucine, tryptophan, histidine, and adenine (SD-LTHA), and adjusted to an OD600 of 0.2. Serial dilutions were prepared, and 10 µL of each dilution was spotted onto SD-LT and SD-LTHA agar. Plates were incubated for 3 d at 28 °C. Growth on SD-LT verified maintenance of both plasmids, whereas growth on SD-LTHA indicated interaction-dependent reporter activation.

### LC-MS/MS and proteomic data processing

For total-proteome analysis, four independently harvested 100 mg leaf samples were analyzed per genotype. Proteins were extracted in 6 M guanidine hydrochloride and precipitated with methanol/chloroform/water. After resolubilization in 3 M urea and 2 M thiourea, 100 µg protein was reduced with 10 mM DTT, alkylated with 50 mM iodoacetamide, digested overnight with 1 µg trypsin, and desalted on C18 StageTips (Rappsilber et al., 2003). Peptides (500 ng) were separated with an Ultimate 3000 RSLC nanoLC system (Thermo Fisher Scientific, Waltham, MA, USA) over a 90-min 5-80% acetonitrile gradient at 250 nL min^-1^ and analyzed with an Impact II QTOF mass spectrometer (Bruker Daltonics, Bremen, Germany). Data-dependent acquisition selected the 18 most abundant precursors from each survey scan, with a dynamic-exclusion time of 30 s.

Co-immunoprecipitated proteins were reduced, alkylated, digested overnight with 0.5 µg trypsin, and desalted on C18 StageTips. Peptides (250 ng) were separated with a nanoElute 2 system (Bruker Daltonics, Bremen, Germany) over a 30-min 5-37% acetonitrile gradient at 250 nL min^-1^ and analyzed on a timsTOF HT mass spectrometer (Bruker Daltonics, Bremen, Germany) in data-dependent PASEF mode. Spectra were acquired from *m/z* 100 to 1,700 over an ion-mobility range of 1/K0 = 0.70-1.50 V s cm^-2^, using 100-ms accumulation and ramp times.

Raw total-proteome and co-immunoprecipitation data were processed with MaxQuant v2.4.4.0 and v2.4.14.0, respectively (Cox and Mann, 2008). Searches used the Arabidopsis UniProt reference proteome (UP000006548; releases 2024_01_15 and 2025_03_07), Trypsin/P specificity, and a maximum of two missed cleavages. Carbamidomethylated cysteine was fixed, whereas oxidized methionine and protein N-terminal acetylation were variable. Peptide-spectrum matches and proteins were filtered at a 1% false-discovery rate. Match between runs was enabled only for total-proteome data, and protein abundance was calculated by MaxLFQ (Cox et al., 2014). MaxQuant output was analyzed in Perseus v2.1.5.0 (Tyanova et al., 2016). Reverse hits, common contaminants, and proteins identified only by a modified peptide were removed. LFQ intensities were log_2_-transformed, and missing values were imputed from a normal distribution. Total-proteome analysis retained proteins detected in at least three of four samples in one genotype. Next to Col-0 and *paff1-amiR 3.1,* a *paff1* knockout and overexpressor line were analyzed. However, Figure 5C only shows changes in protein abundances in Col-0 vs *paff1-amiR 3.1* as determined by a two-sided Student’s *t*-test with permutation-based FDR 0.05, S0 = 0.1. Co-immunoprecipitation analysis retained proteins detected in at least two of three samples in either genotype. Two-sided Student’s *t* tests (permutation-based FDR 0.05, S0 = 0.1) were used to compare genotypes, and the co-immunoprecipitation volcano plot displays the prespecified enrichment and nominal *P*-value thresholds given in the legend to Figure 9B.

### Chloroplast transcript analysis

Total RNA was isolated from 50-100 mg frozen leaf tissue with TRIzol (Invitrogen, Thermo Fisher Scientific, Waltham, MA, USA) and purified with Direct-zol RNA Miniprep columns (Zymo Research, Irvine, CA, USA). Tissue was collected from 3-week-old plants, except that the slow-growing *paff1-crispr* line was harvested at 6 weeks. Paired-end libraries were sequenced on an Illumina HiSeq 2500 (Novogene (UK) Company Ltd., Cambridge, UK). Reads were trimmed with Trimmomatic, inspected with FastQC, and mapped to TAIR10 with TopHat2 v2.1.1 using an unstranded library setting and a maximum intron length of 5,000 bp (Kim et al., 2013; Bolger et al., 2014). Chloroplast reads were analyzed with ChloroSeq (Castandet et al., 2016; Michel et al., 2018). Two allowed alignments per read accounted for the chloroplast inverted repeats. Exon and intron coverage, splice-junction use, and RNA-editing frequencies were evaluated.

### Sequence, PaxDB analysis and structural modeling

PAFF1 homologs were identified by protein BLAST searches of NCBI and Phytozome v13 (Goodstein et al., 2012). Chloroplast transit peptides, transmembrane domains and interfacial segments were predicted with DeepTMHMM2 (Teufel et al., 2026). PAFF1 homologs shown in **Supplemental Figure 1** were searched against the Pfam DUF3082 profile HMM PF11282.14 with PyHMMER 0.12.3, using Pfam gathering cutoffs of 25 bits for both sequence and domain scores (Eddy, 2011; Mistry et al., 2021; Larralde and Zeller, 2023). Accession numbers for all sequences included in the conservation analysis are provided in **Supplemental Table 3**. Protein sequences shown in **Supplemental Figure 2** were aligned in CLC Main Workbench 25 with a gap-open cost of 5, gap-extension cost of 1, and inexpensive terminal gaps. Pairwise identity and similarity were calculated with EMBOSS Needle (Needleman and Wunsch, 1970; Rice et al., 2000) and the EBLOSUM62 matrix (Henikoff and Henikoff, 1992) after removal of predicted transit peptides by TargetP 2.0 (Armenteros et al., 2019).

To compare PAFF1 abundance with chloroplast ATP synthase structural subunits and known assembly factors, PaxDB abundance files for Arabidopsis (taxon 3702) were analyzed (Huang et al., 2026). Nineteen nonintegrated datasets annotated as cotyledon, juvenile leaf, leaf, rosette, or shoot were selected. The nine structural subunits (α, β, γ, δ, ε, a, b, b′, and c) and five assembly-associated proteins (CGL160, PAFF1, PAB, BFA1, and CGLD11) were chosen for the analysis. Median abundance and observed range, expressed in parts per million, were calculated for each protein across datasets in which it was quantified. Missing entries were excluded. Dataset identifiers, protein mappings, and individual values are provided in the accompanying **Supplementary Data Set 3**.

Protein complexes were predicted with AlphaFold 3 via AlphaFold Server (Abramson et al., 2024) for Arabidopsis, Chlamydomonas, and Synechocystis. For each species, PAFF1 was modeled with the F_o_ sector (subunit a, the peripheral stalk subunits b and b′, and the c-ring). In a separate set of predictions, the PAFF1 DUF3082 fragment was modeled with subunit a and the c-ring only. Both assemblies were also predicted without PAFF1 or DUF3082 using the same ATP synthase subunit sequences and copy numbers. The PAFF1 inputs comprised residues 44-266, 91-317, and 1-107, and the corresponding DUF3082 inputs comprised residues 151-227, 164-241, and 16-94, respectively. The subunit a inputs comprised residues 21-249, 9-238, and 43-276, respectively. Residue numbering refers to the reference protein sequences. The c-ring was modeled with 13 copies of subunit c for Chlamydomonas and 14 for the other two species.

Five models were generated per job. Model 0 from each of the 12 jobs was used for the structural comparison. Overall model confidence was assessed using the predicted template modeling score (pTM), and interface confidence using the interface predicted template modeling score (ipTM). Predicted aligned error (PAE) and predicted local distance difference test (pLDDT) scores were used to assess confidence in relative placement and local structure, respectively. Structures were visualized in Mol* Viewer v5.13.1 (Sehnal et al., 2021), with either subunit-specific or pLDDT coloring.

### Accession numbers

Sequence data are available under the following identifiers: *Arabidopsis thaliana PAFF1*, *AT3G15110*; *Chlamydomonas reinhardtii PAFF1*, *Cre03.g167400*; and *Synechocystis* sp. PCC 6803 PAFF1, *slr0438* (BAA10257.1). Identifiers for the complete set of proteins used in the comparative analysis are listed in **Supplemental Table 3**.

## Results

### PAFF1 is a conserved membrane protein of oxygenic phototrophs

PAFF1 was initially identified as a candidate chloroplast ATP synthase biogenesis factor in a co-immunoprecipitation assay with CGL160-specific antibodies, in which it was among the most strongly enriched proteins (Reiter et al., 2023). The *Arabidopsis thaliana* gene *AT3G15110* encodes a 266-aa protein. DeepTMHMMv2 predicted cleavage of a 43-aa chloroplast transit peptide, leaving a mature protein with a calculated molecular mass of 23.6 kDa (Teufel et al., 2026). Three membrane-spanning helices were predicted in the mature region (**Figure 1A**). The second and third helices overlap with the domain of unknown function DUF3082, whereas a short additional helix is predicted to lie approximately parallel to the membrane between the first transmembrane segment and this conserved domain. Reported post-translational modifications of Arabidopsis PAFF1 include acetylation of Lys_136_ between the first and second transmembrane helices and phosphorylation of Thr_242_ and Ser_248_ in the C-terminal tail. A proteolytic N terminus was mapped to Glu_53_, downstream of the predicted transit peptide (Willems et al., 2019).

**Figure 1.**
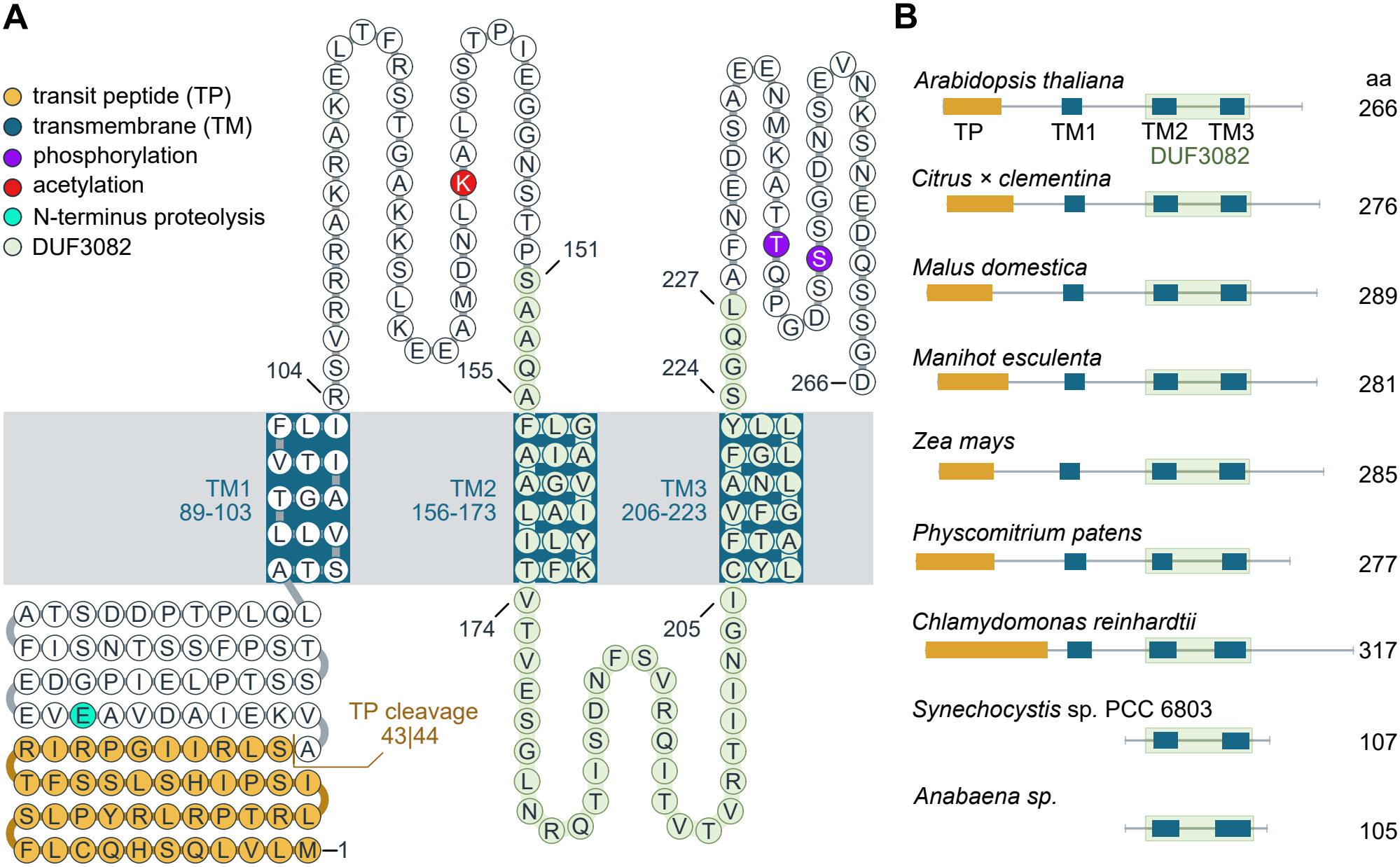
PAFF1 contains a conserved membrane domain shared by oxygenic phototrophs. **(A)** Domain organization and predicted membrane topology of *Arabidopsis thaliana* PAFF1. The chloroplast transit peptide (TP), three predicted transmembrane (TM) helices and domain of unknown function 3082 (DUF3082) are highlighted in orange, dark blue and light green, respectively. Phosphorylation and acetylation sites are indicated in purple and red, respectively, and the N-terminal proteolytic cleavage site is marked in cyan. **(B)** Domain organization of representative PAFF1 homologs from land plants, green algae, and cyanobacteria. The comparison highlights the conserved DUF3082 region. **Alt text:** A topology diagram places the Arabidopsis PAFF1 transit peptide before three predicted membrane-spanning helices and marks the cleavage and modification sites. A comparison across land plants, green algae, and cyanobacteria shows that the final two helices lie within DUF3082. The two cyanobacterial examples lack the upstream helix shown in the eukaryotic examples.

Database searches recovered PAFF1-related proteins throughout the green lineage, diatoms, red algae and in cyanobacteria (**Figure 1B; Supplemental Figure 1**). Sequence conservation was not distributed uniformly across the protein. After exclusion of the predicted transit peptide, PAFF1 from *Physcomitrium patens*, Chlamydomonas, and *Synechocystis* sp. PCC 6803 showed 43%, 23%, and 14% identity, respectively, to the Arabidopsis protein (**Supplemental Figure 2**). The corresponding values increased to 60%, 44%, and 31% when the comparison was restricted to DUF3082. By contrast, the first predicted transmembrane segment was present in the sampled eukaryotic sequences but was not apparent in the cyanobacterial homologs. These comparisons identify DUF3082 as the ancestral core of PAFF1 and indicate that additional N-terminal membrane features arose or were retained after the emergence of photosynthetic eukaryotes.

### PAFF1 occupies ATP synthase-rich regions of the thylakoid membrane

The subcellular localization of PAFF1 was first examined in mesophyll protoplasts isolated from stable PAFF1-eGFP plants. The eGFP signal coincided with chlorophyll autofluorescence and was confined to chloroplasts (**Figure 2A**). For biochemical detection, an antibody was raised against PAFF1 residues 42-151, corresponding to the N-terminal region of the mature protein. Membrane-extraction assays followed by immunoblotting were then used to determine whether mature PAFF1 is embedded in the thylakoid membrane or associated peripherally. Isolated wild-type thylakoids were treated with sodium chloride, sodium carbonate, calcium chloride, sodium hydroxide, or urea and subsequently separated into soluble and membrane fractions. PAFF1 remained in the membrane pellet after every treatment, matching the behavior of the integral photosystem I (PSI) subunit PsaA. The peripheral PSI subunit PsaD was released into the supernatant under the disruptive conditions (**Figure 2B**). The resistance of PAFF1 to ionic, alkaline, and chaotropic extraction therefore corroborates the predicted multi-pass topology and identifies PAFF1 as an integral thylakoid protein. The thylakoid membrane is laterally heterogeneous in land plants, and assembled ATP synthase is concentrated in non-appressed regions (Daum et al., 2010; Wietrzynski et al., 2025). We therefore compared the distribution of PAFF1 among grana cores, grana margins, and stroma lamellae obtained by differential fractionation. Enrichment of PsbC in grana cores, PetA and CURT1B in grana margins, and the stromal protein CSP41b in the soluble fraction confirmed the separation of the compartments (**Figure 2C**). The ATP synthase markers cF_1_-γ and cF_o_-b were most abundant in grana margins and stroma lamellae. CGL160 and PAFF1 displayed the same distribution, with little signal in the grana-core fraction and no signal at the expected molecular mass in the stroma. Thus, PAFF1 is enriched in the non-appressed membrane domains that also contain the thylakoid ATP synthase.

**Figure 2.**
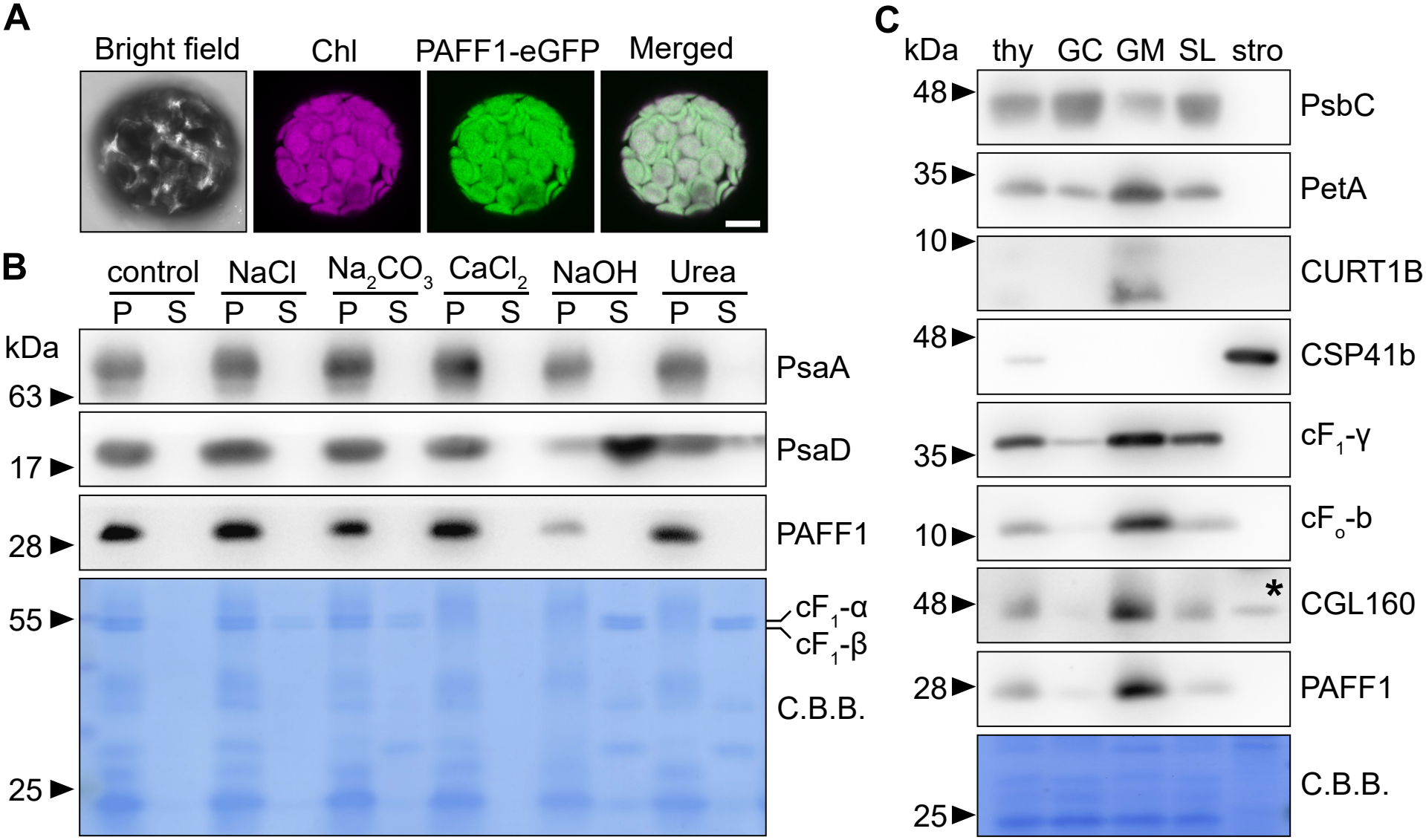
PAFF1 localizes to ATP synthase-rich regions of the thylakoid membrane. **(A)** Confocal fluorescence microscopy of protoplasts isolated from a pool of stably transformed PAFF1-eGFP lines. Chlorophyll (Chl) autofluorescence and PAFF1-eGFP fluorescence are shown separately and overlaid in the merged image. Scale bar, 10 µm. **(B)** Membrane extraction analysis of PAFF1. Thylakoid membranes isolated from wild-type Col-0 plants were resuspended in 50 mM HEPES/KOH, pH 7.5, supplemented with 2 M NaCl, 0.1 M Na_2_CO_3_, 1 M CaCl_2_, 0.1 M NaOH or 6 M urea, or without additives (control). Following incubation on ice for 30 min, samples were separated into insoluble pellet (P) and soluble supernatant (S) fractions and analyzed by SDS-PAGE and immunoblotting. PsaA and PsaD served as controls for integral and peripheral membrane proteins, respectively. Polyvinylidene difluoride (PVDF) membranes were stained with Coomassie Brilliant Blue G-250 (C.B.B.) to assess protein loading. The migration positions of cF_1_-α and cF_1_-β are indicated. **(C)** Chloroplasts isolated from WT Col-0 plants were separated into membrane and stromal fractions. Thylakoid membranes (T) were further fractionated into grana cores (GC), grana margins (GM) and stroma lamellae (SL). Samples corresponding to 1 µg chlorophyll for total thylakoids and thylakoid subfractions, and 10 µg protein for the stromal fraction, were separated by SDS-PAGE and analyzed by immunoblotting. Antibodies against PsbC (a photosystem II (PSII) core antenna protein enriched in grana cores), PetA (major cytochrome *b_6_f* complex subunit), CURT1B (a grana-margin marker), CSP41b (a stromal marker), cF_1_-γ and cF_o_-b (markers of the ATP synthase cF_1_ and cF_o_ sectors, respectively) were used to assess fraction composition. The fractions were also probed for CGL160 and PAFF1. The asterisk indicates a nonspecific signal. **Alt text:** PAFF1-eGFP fluorescence overlaps chlorophyll autofluorescence in a protoplast and immunoblots show that PAFF1 remains in the membrane pellet after extraction. Fractionation blots reveal that PAFF1 and CGL160 are enriched in grana margins and stroma lamellae, alongside the ATP synthase markers cF_1_-γ and cF_o_-b. Both factors show little signal in grana cores and no band at the expected molecular mass in the soluble stroma.

### Independent *paff1* alleles reveal a PAFF1 dosage-dependent growth defect

To elucidate the consequences of PAFF1 depletion, we generated an allelic series using three artificial microRNAs (amiRNAs) directed against different regions of the *PAFF1* transcript and two CRISPR/Cas9 editing constructs (**Figure 3A**). Independent homozygous lines were selected, and PAFF1 abundance was determined by immunodetection. Two lines derived from the third amiRNA construct, *paff1-amiR 3.1* and *paff1-amiR 3.2*, retained approximately 5% and 8% of wild-type PAFF1, respectively (**Figure 3B, Supplemental Figure 3A**). We therefore refer to these genotypes as knockdowns. No PAFF1 signal was detected in the lines generated with the other two amiRNAs or in either edited line, even after prolonged exposure. These lines constituted an independently derived set of functional knockouts.

**Figure 3.**
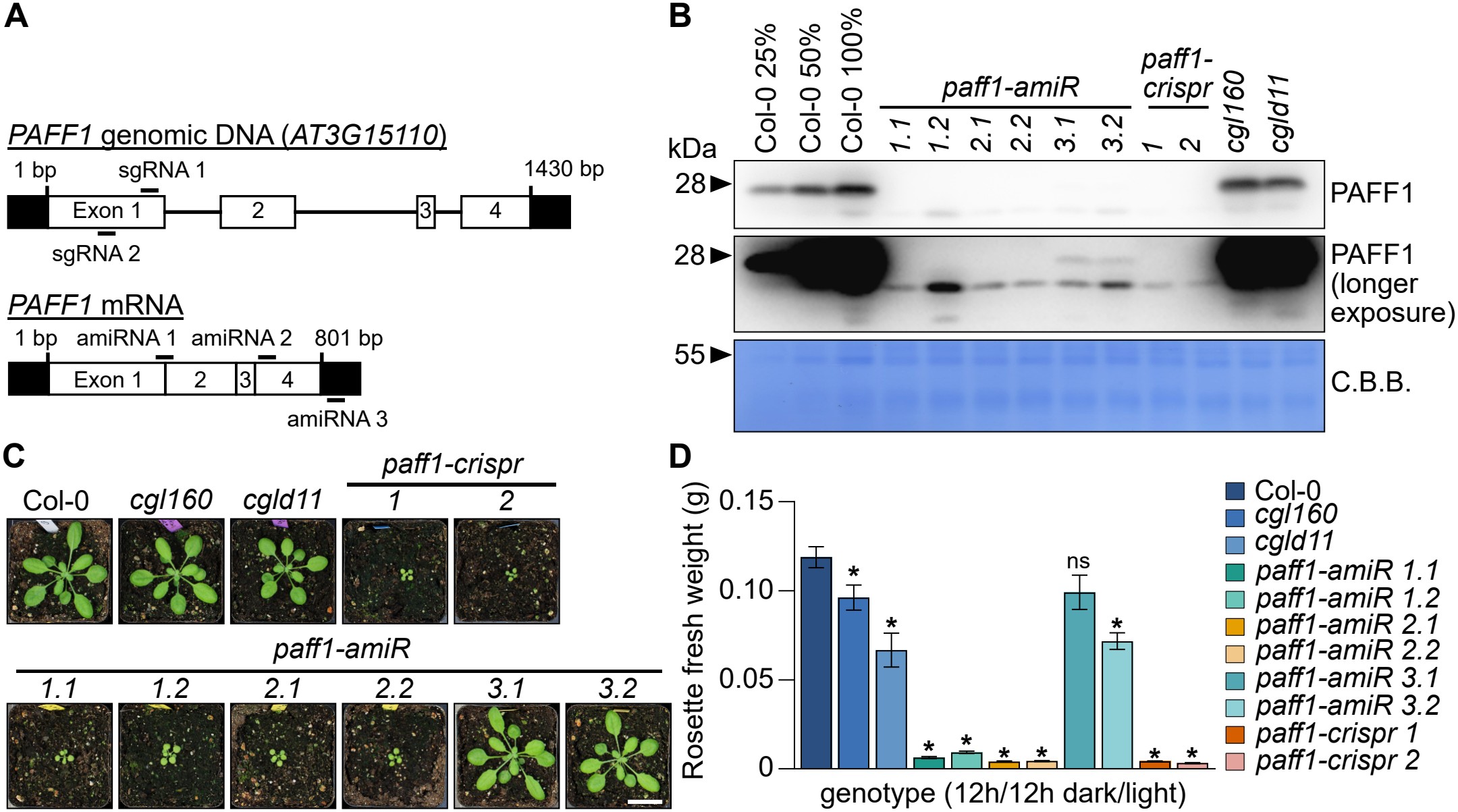
Independent *paff1* alleles reveal a PAFF1 dosage-dependent growth defect. **(A)** Schematic representation of the *PAFF1* gene (top) and transcript (bottom) in *Arabidopsis thaliana*. Exons are shown as numbered white boxes, introns as connecting black lines, and untranslated regions (UTRs) as black rectangles. Black bars indicate the target sites of the single-guide RNAs (sgRNAs) used to generate CRISPR/Cas9 knockout lines and of the three artificial microRNAs (amiRNAs) targeting different regions of the *PAFF1* transcript. **(B)** Immunoblot analysis of PAFF1 abundance in total leaf protein extracts from wild-type Col-0, *paff1-amiR*, *paff1-crispr*, *cgl160* and *cgld11* plants. Samples corresponding to 2 mg leaf fresh weight (100%), together with WT dilutions corresponding to 25% and 50% of this amount, were separated by SDS-PAGE and analyzed using PAFF1-specific antibodies. Polyvinylidene difluoride (PVDF) membranes were stained with Coomassie Brilliant Blue G-250 (C.B.B.) to assess protein loading. **(C)** Representative phenotypes of 4-week-old wild-type Col-0, *cgl160*, *cgld11*, *paff1-crispr* and *paff1-amiR* plants grown under a 12-h light/12-h dark photoperiod at 100 µmol photons m^-2^ s^-1^. Scale bar, 2 cm. **(D)** Rosette fresh weight of 4-week-old WT and mutant plants grown under the conditions described in (B). Bars and error bars represent means ± the standard error of the mean (SEM) for 10-14 plants per genotype. Statistical significance was assessed by ordinary one-way analysis of variance (ANOVA) followed by Dunnett’s multiple comparisons test using a pooled variance. Asterisks indicate significant differences relative to WT (*, *P* < 0.05); ns, not significant. **Alt text:** A gene and transcript map marks the knockout and knockdown target sites. PAFF1 is undetectable in the knockout lanes and reduced in the knockdowns. Rosette photographs and fresh-weight bars show the strongest growth defects in the knockouts and several knockdowns, whereas knockdown lines 3.1 and 3.2 are less affected.

To determine how differences in PAFF1 abundance affect plant growth, we assessed the allelic series under different light regimes. After four weeks under 12-h light/12-h dark cycles, both knockdown lines formed smaller rosettes than wild type but remained substantially larger than plants in which PAFF1 was undetectable (**Figure 3C**). The knockout-class lines were strongly dwarfed and accumulated only approximately 5% of wild-type rosette fresh weight (**Figure 3D**). Comparable phenotype classes were obtained with amiRNA and genome-edited plants. Short-day, long-day, high-light, and fluctuating-light experiments reproduced the same ordering of genotypes, although the absolute differences varied with the light regime (**Supplemental Figure 3B**). A T-DNA insertion line (SALK_151651C) obtained from the SALK collection (Alonso et al., 2003) retained approximately 40% *PAFF1* transcripts leading to PAFF1 protein accumulation and was therefore classified as a partial knockdown rather than a loss-of-function allele (**Supplemental Figure 4A-C**). Because this line displayed no detectable growth or photosynthetic phenotype (**Supplemental Figure 4D**), it was excluded from subsequent analyses. Taken together, the allelic series supports a dosage-dependent relationship between PAFF1 abundance and vegetative growth.

### PAFF1 deficiency restricts thylakoid proton conductivity and photosynthetic electron transport

We first examined PSII performance and the partitioning of absorbed light energy by chlorophyll *a* fluorescence imaging. Maximum PSII efficiency (Fv/Fm) remained close to wild type in both *paff1-amiR 3* lines and the CRISPR-generated mutants. Only the most severely affected amiRNA lines showed a decrease, from approximately 0.77 in wild type to approximately 0.65 (**Figure 4A and 4B**). By contrast, parameters measured after light induction revealed a PAFF1-dependent impairment of photosynthetic electron transport. Y(II) was approximately 0.49 in wild type, 0.30 in the knockdown lines, and 0.12 in the knockout lines (**Figure 4B**). Regulated nonphotochemical energy dissipation [Y(NPQ)] changed in the opposite direction, increasing from approximately 0.25 in wild type to 0.45 in the knockdowns and 0.60 in plants lacking detectable PAFF1. Y(NO), which reports non-regulated energy loss, remained similar across genotypes.

We then monitored the electrochromic shift to determine thylakoid proton conductivity as a functional proxy for chloroplast ATP synthase activity (Kramer and Crofts, 1989). The relaxation rate after a light-to-dark transition, used to estimate proton conductivity (g_H⁺_), fell to roughly half of the wild-type value in *paff1-amiR 3.1* and *paff1-amiR 3.2* and to about one-third in the knockout lines (**Figure 4C**). In parallel, the light-induced *pmf* increased, reaching approximately two- to threefold the wild-type value in the knockout lines (**Figure 4D**). Taken together, the photosynthetic phenotype increased in severity as PAFF1 abundance declined.

### PAFF1 is specifically required for chloroplast ATP synthase accumulation

We next asked whether the growth and photosynthetic defects reflected a general disturbance of the photosynthetic apparatus or a preferential loss of ATP synthase. Immunoblot analyses across the allelic series revealed a pronounced decrease in markers from both enzyme sectors (**Figure 5A**). cF_1_-γ and cF_o_-b accumulated to approximately 30% to 40% of wild-type levels in *paff1-amiR 3.1* and *paff1-amiR 3.2* but to only 10% to 30% in lines without detectable PAFF1 (**Figure 5B**). The stepwise decline in ATP synthase abundance paralleled the decrease in PAFF1 abundance and the increasing severity of the growth and photosynthetic phenotypes. By comparison, PsbB and PetA, marker subunits for PSII and the cytochrome *b_6_f* (Cyt *b_6_f*) complex, remained near wild-type abundance. PsaC was moderately decreased to 65% to 85% of wild type. A similar PsaC response in the ATP synthase assembly mutants *cgl160* and *cgld11* suggested that this smaller decrease was secondary to impaired energy conversion rather than evidence of a broad failure of thylakoid-complex accumulation. CGL160 abundance was also moderately reduced in the two *PAFF1* knockdowns, whereas PAFF1 remained at wild-type levels in *cgl160* and *cgld11* (**Supplemental Figure 4E**).

We tested the selectivity of the defect without relying on individual immunoblot markers by comparing the leaf proteomes of wild type and *paff1-amiR 3.2*. The knockdown was chosen because it provided sufficient material while retaining a clear chloroplast ATP synthase deficient phenotype. Five of the seven ATP synthase subunits quantified by mass spectrometry - α (AtpA), β (AtpB), γ (AtpC), δ (AtpD), and b (AtpF) - were significantly less abundant in the mutant (**Figure 5C; Supplementary Data Set 1**). In contrast, most detected components of PSI, PSII, Cyt *b_6_f*, NDH complex, and the Calvin-Benson-Bassham cycle showed only minor changes that were not statistically significant. The proteome-wide pattern therefore agreed with the immunoblot analysis and localized the major defect to ATP synthase.

Although its integral thylakoid localization points to a membrane-associated function, PAFF1 might additionally influence expression of the six plastome-encoded ATP synthase subunits. We therefore examined whether changes in the accumulation, processing, or editing of plastid *atp* RNAs could explain the low abundance of the corresponding proteins (**Supplemental Figure 5A**). RNA sequencing was performed for wild type, the *paff1-amiR 3.2* knockdown, the *paff1-crispr 2* knockout, and the two reference assembly mutants. Coverage across the *atpI/H/F/A* and *atpB/E* transcription units showed only modest, nonuniform differences among genotypes (**Supplemental Figure 5B**). Likewise, changes in *atpF* intron removal and editing were small (**Supplemental Figure 5B**). Importantly, coverage, editing or splicing efficiency did not follow the PAFF1 dosage series. The knockout did not consistently show stronger effects on gene expression than the knockdown. The magnitude and pattern of the chloroplast transcript changes therefore cannot explain the 60% to 90% decrease in ATP synthase proteins. These results place the principal requirement for PAFF1 downstream of the accumulation and processing of plastid *atp* RNAs and point instead to a post-transcriptional defect in ATP synthase biogenesis.

### PAFF1 promotes efficient accumulation of the ATP synthase holocomplex

To determine how PAFF1 depletion affects ATP synthase complex formation, we first sought to establish native electrophoresis conditions that preserved the Arabidopsis holocomplex. Following previous studies, initial experiments used *n*-dodecyl β-D-maltoside (β-DM) to solubilize thylakoid membranes (Rühle et al., 2014; Grahl et al., 2016). Under these conditions, the holocomplex and a smaller cF_1_-containing species had been detected with higher signal intensities, consistent with substantial detergent-induced dissociation. We therefore replaced β-DM with digitonin, reduced the concentration of Coomassie Brilliant Blue G-250 in the loading buffer, and adopted a mini-gel format to shorten the electrophoretic separation (**Supplemental Figure 6A**). Under these optimized conditions, a dominant high-molecular-mass ATP synthase band was preserved, while the smaller cF_1_-containing species remained detectable (**Supplemental Figure 6B**). Based on these results, all subsequent blue-native PAGE analyses were performed with freshly prepared, digitonin-solubilized thylakoids.

Immunodetection with antibodies against the chloroplast ATP synthase subunits resolved two principal signals (**Figure 6A**). The upper band reacted with antibodies from both cF_1_ and cF_o_ and was assigned to the holocomplex. A faster-migrating band was detected reproducibly with several cF_1_ antibodies and was designated as a membrane-associated cF_1_ intermediate. Apparent bands at a comparable position in some cF_o_ and cF_1_ blots were subsequently identified as non-specific by two-dimensional electrophoresis and were excluded from quantification (**Supplemental Figure 7A and B**). Because the knockout lines yielded insufficient leaf material for reproducible native analysis, we focused on the two independent *paff1-amiR 3* lines and included *cgl160* and *cgld11* as reference assembly mutants.

**Figure 4.**
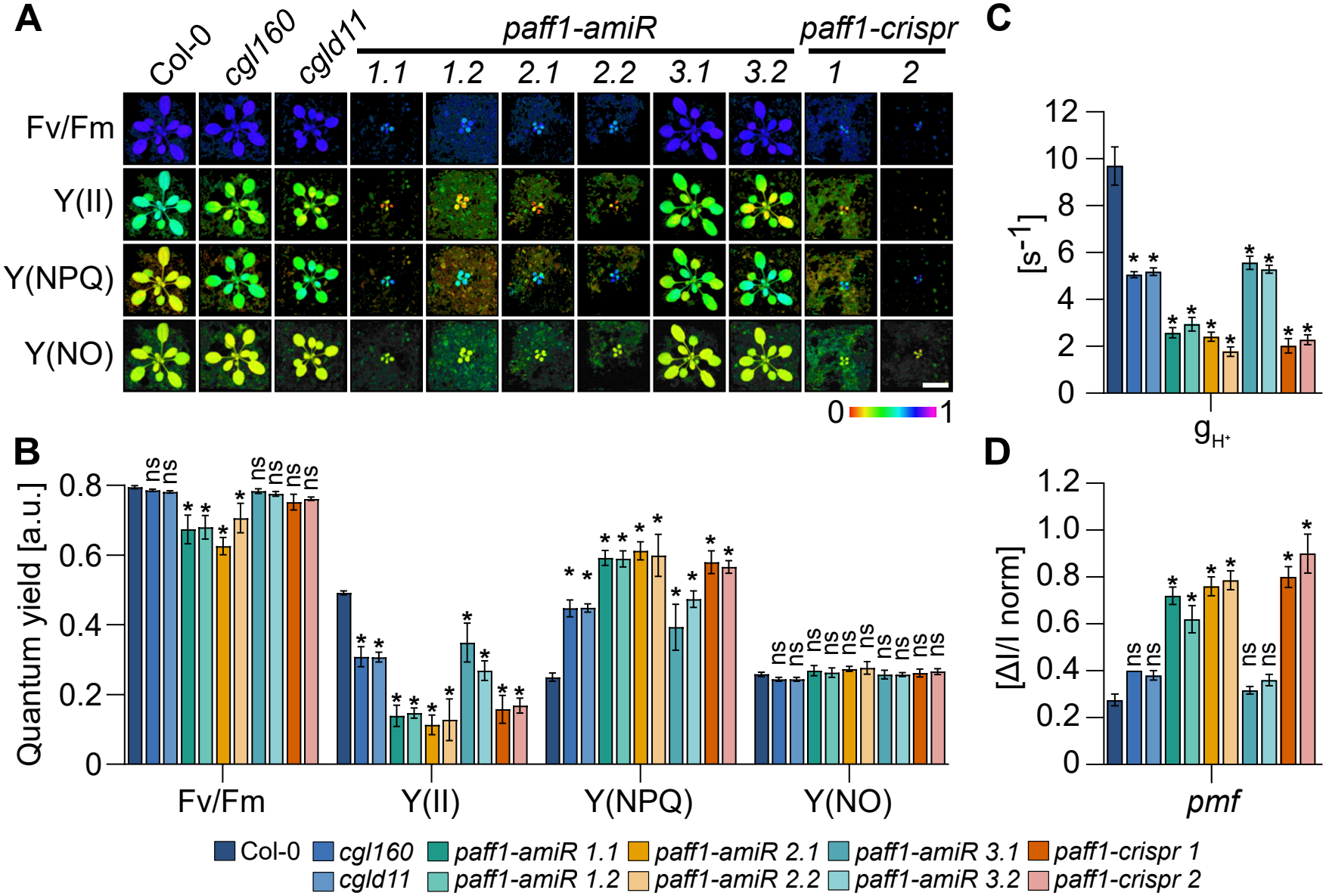
PAFF1 deficiency limits thylakoid proton efflux. **(A)** Representative chlorophyll fluorescence images of 4-week-old wild-type (WT) and mutant plants grown in a controlled-environment chamber under a 12-h light/12-h dark photoperiod. The maximum quantum yield of photosystem II (PSII) (Fv/Fm) was determined after 30 min of dark adaptation. The effective quantum yield of PSII photochemistry, Y(II), and the quantum yields of regulated and non-regulated energy dissipation, Y(NPQ) and Y(NO), respectively, were determined after 360 s of illumination at 72 µmol photons m^-2^ s^-1^. Measurements were performed using a HEXAGON Imaging-PAM system (Walz). Values are displayed on a rainbow color scale ranging from 0 to 1. **(B)** Quantification of the chlorophyll fluorescence parameters shown in (A). **(C)** Thylakoid proton conductivity (g_H⁺_) estimated from electrochromic shift (ECS) relaxation kinetics. ECS decay curves were fitted with a first-order exponential decay function, and g_H⁺_ was calculated as the inverse of the fitted time constant (g_H⁺_= 1/τ; s^-1^). Measurements were performed on 3-6 individual plants per genotype grown under short-day conditions. **(D)** Estimation of proton motive force (*pmf*) from ECS dark-interval relaxation kinetics recorded after 10 min of illumination. The total amplitude of the P515 difference absorbance signal was normalized to the response to a single-turnover flash applied 4 min after ECS recording. Measurements were performed on 4-7 individual plants per genotype. In (B), (C) and (D), values represent means ± SEM. Statistical significance was assessed by two-way ANOVA followed by Dunnett’s multiple comparisons test. Asterisks indicate significant differences relative to WT (*, *P* < 0.05); ns, not significant. **Alt text:** Fluorescence images and bar charts show reduced effective PSII yield and generally increased regulated energy dissipation in the mutants, with smaller changes in maximum PSII yield and little change in nonregulated dissipation. Electrochromic shift measurements display lower proton conductivity and generally higher proton motive force in PAFF1-deficient plants.

**Figure 5.**
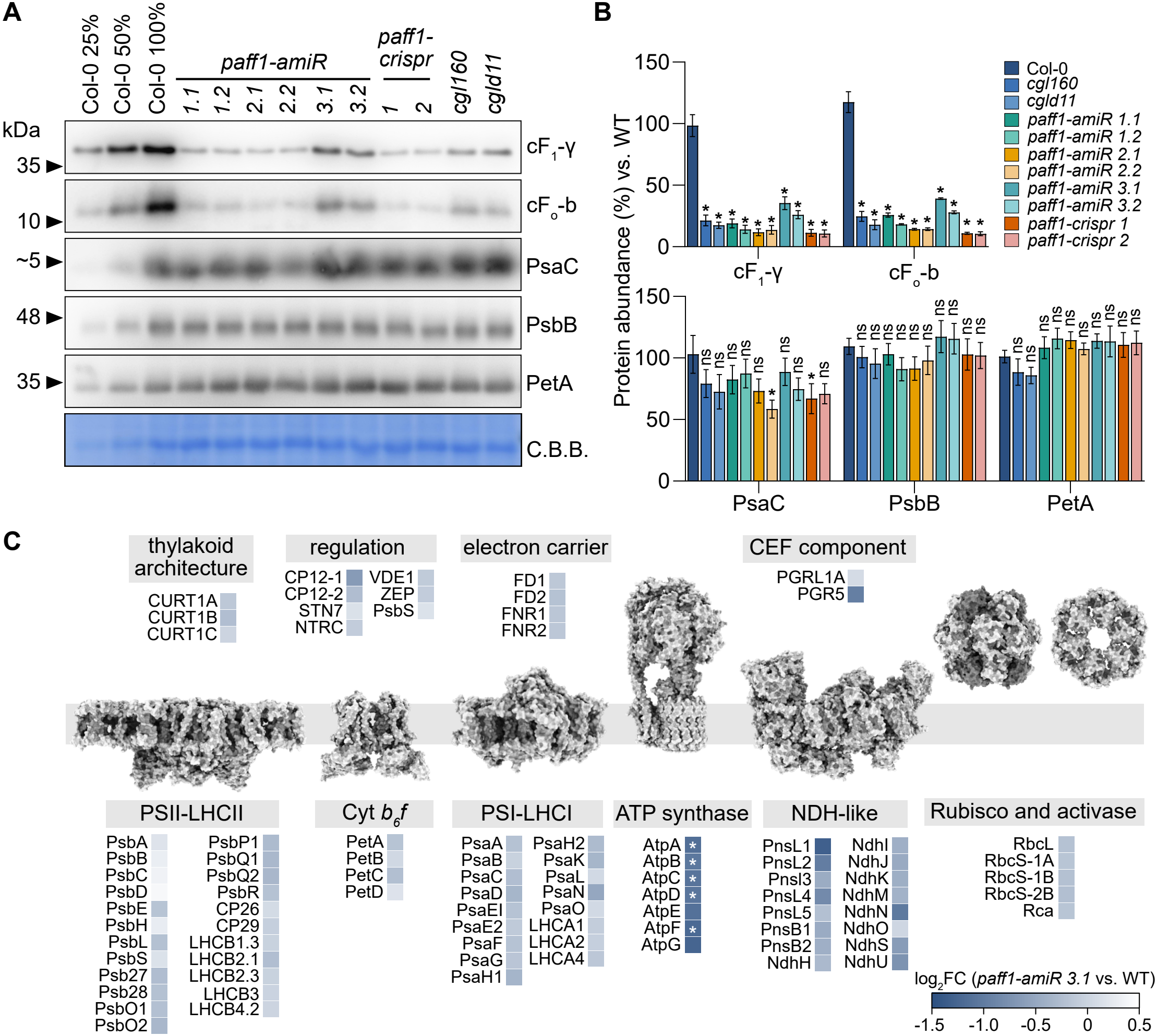
PAFF1 deficiency preferentially depletes chloroplast ATP synthase subunits. **(A)** Immunoblot analysis of thylakoid protein abundance in wild-type (WT) Col-0, *paff1-amiR*, *paff1-crispr*, *cgl160* and *cgld11* plants. Samples corresponding to 2.5 µg chlorophyll (100%), together with WT dilutions corresponding to 25% and 50% of this amount, were separated by SDS-PAGE and analyzed using antibodies against subunits of the chloroplast ATP synthase (cF_1_-γ and cF_o_-b), photosystem I (PSI) (PsaC), photosystem II (PSII) (PsbB) and the cytochrome *b_6_f* complex (PetA). Polyvinylidene difluoride (PVDF) membranes were stained with Coomassie Brilliant Blue G-250 (C.B.B.) to assess protein loading. **(B)** The immunoblot signals were quantified relative to the corresponding WT signals. Values represent means ± SEM (n = 3-7 independent preparations from separately grown plants per genotype). Statistical significance was assessed by two-way analysis of variance (ANOVA) followed by Dunnett’s multiple comparisons test. Asterisks indicate significant differences relative to WT (*, *P* < 0.05); ns, not significant. **(C)** Heatmap of relative protein abundance in *paff1-amiR 3.2* compared with WT Col-0, based on quantitative proteomics of four biological replicates per genotype. Selected thylakoid complex subunits and photosynthesis-related proteins are shown. Colors indicate log_2_ fold changes in protein abundance relative to WT, ranging from dark blue (log_2_ fold change < -1.5) to white (log_2_ fold change > +0.5). Asterisks indicate significant differences relative to WT determined by two-sided Student’s *t*-tests (*, *P* < 0.05). Structures of photosynthetic complexes were obtained from the PDB data bank and formatted using ChimeraX (PSII-LHCII, 9LK4; Cyt *b_6_f*, 9ES7; PSI-LHCI, 9GBI; ATP synthase, 6FKF; NDH complex, 7EU3; Rubisco, 9N37; Rubisco activase, 3ZW6). **Alt text:** Immunoblots and bar charts show that ATP synthase subunits γ and b decline more strongly than photosystem and cytochrome *b_6_f* markers. In the proteomics heatmap for knockdown line 3.2, ATP synthase subunits show a consistently larger decrease than most other groups shown.

**Figure 6.**
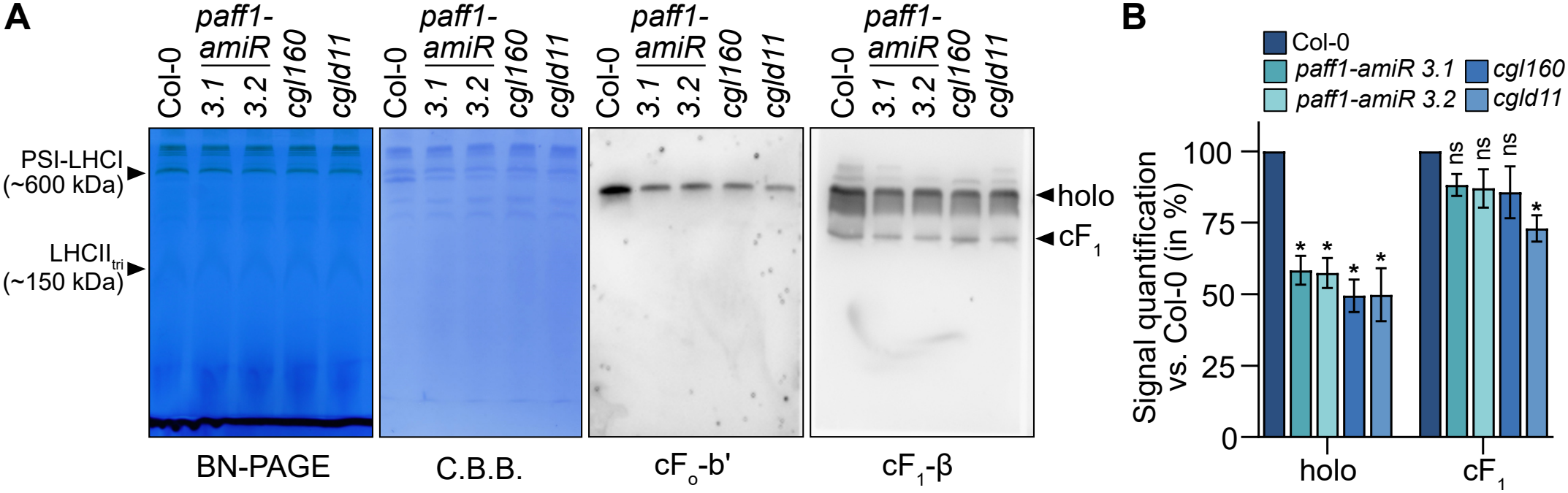
PAFF1 is required for efficient accumulation of the ATP synthase holocomplex. **(A)** Blue-native polyacrylamide gel electrophoresis (BN-PAGE) analysis of thylakoid protein complexes from wild-type (WT) Col-0, the *paff1-amiR* knockdown lines *3.1* and *3.2*, and the ATP synthase assembly mutants *cgl160* and *cgld11*. Thylakoid samples corresponding to 10 µg chlorophyll were solubilized with 1.5% (w/v) digitonin and separated by BN-PAGE. Following separation, proteins were denatured in the gels, transferred to PVDF membranes and probed with antibodies against cF_o_-b′ and cF_1_-β. Membranes were stained with Coomassie Brilliant Blue G-250 (C.B.B.) to visualize complexes lacking chlorophyll-binding proteins. Black arrowheads indicate the cF_1_F_o_ holocomplex and the thylakoid membrane-associated cF_1_ intermediate. **(B)** Relative abundance of the cF_1_F_o_ holocomplex and the membrane-associated cF_1_ intermediate. Signals from immunoblots probed with antibodies against cF_1_ or cF_o_ subunits were quantified relative to the corresponding WT signals. Values are means ± SEM (n = 5-9 independent thylakoid preparations from separately grown plants per genotype). Asterisks indicate significant differences from WT following two-way analysis of variance (ANOVA) and Dunnett’s multiple comparisons test (*, *P* < 0.05); ns, not significant. **Alt text:** Native gels and immunoblots resolve the chloroplast ATP synthase holocomplex and a smaller membrane-associated cF_1_ intermediate. Quantification shows a clear decrease in the holocomplex in both *PAFF1* knockdowns, whereas the intermediate remains closer to wild-type abundance.

*PAFF1* knockdowns contained only approximately 50% to 60% of the wild-type holocomplex signal (**Figure 6B**). The membrane-associated cF_1_ species was also reduced, but to a lesser extent, and remained at approximately 70% to 90% of wild type. This differential effect was reproduced across immunodetections with different antibodies and biological replicates (**Supplemental Figure 7A and B**). Hence, when PAFF1 abundance is reduced, a cF_1_-containing membrane intermediate can still form, whereas holocomplex assembly is clearly impaired.

### Soluble and membrane-associated cF_1_ intermediates accumulate or persist in *PAFF1* knockdown lines

To define the lower native species, we separated digitonin-solubilized thylakoid complexes first by blue-native PAGE and then by denaturing electrophoresis. In wild type, *paff1-amiR 3.2*, and *cgl160*, cF_1_-α, cF_1_-β, cF_1_-γ, and cF_1_-ε aligned at the position of both the holocomplex and the smaller membrane-associated complex (**Figure 7**). cF_1_-δ was readily detected in the holocomplex and at low molecular mass but did not form a discrete spot at the position of the intermediate. The four tested cF_o_ subunits were likewise confined to the holocomplex or lower-molecular-mass species. In particular, the cF_o_-c signal adjacent to, but not coincident with, the cF_1_ intermediate was consistent with the c-ring. These migration patterns distinguish the cF_1_ species from the holoenzyme and indicate that it contains at least α, β, γ, and ε but no stably detectable membrane-sector subunit.

**Figure 7.**
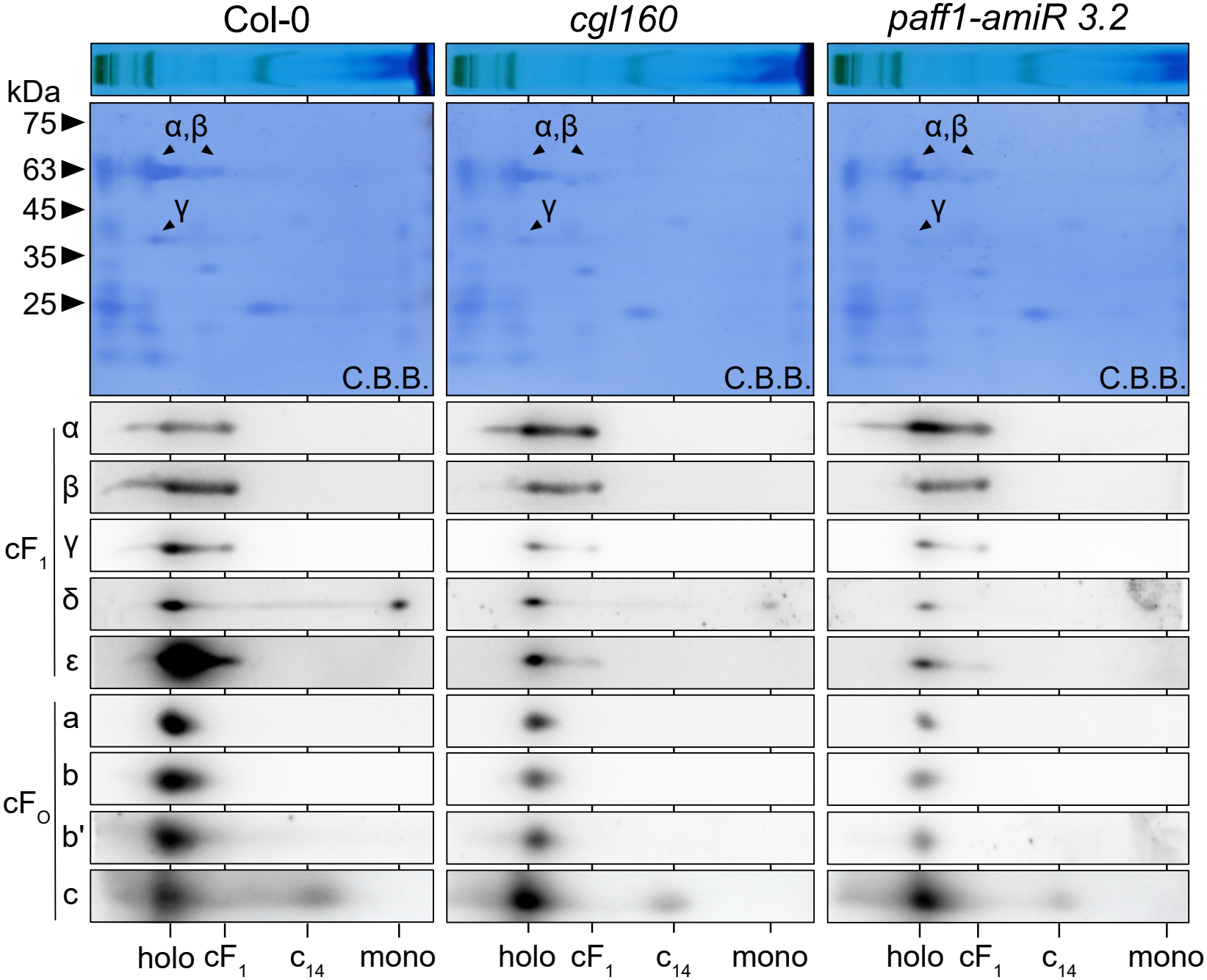
Subunit composition of the membrane-associated cF_1_ intermediate in PAFF1-deficient plants. Thylakoid membranes from WT Col-0, the *paff1-amiR* line *3.2*, and the *cgl160* mutant were solubilised with 1.5% (w/v) digitonin. Proteins were separated by BN-PAGE in the first dimension and SDS-PAGE in the second dimension, transferred to PVDF membranes and probed with antibodies against individual cF_1_F_o_ subunits. The positions of the cF_1_F_o_ holocomplex (holo), the membrane-associated cF_1_ intermediate (cF_1_), the c_14_ ring (c_14_) and monomers (mono) are indicated. Coomassie Brilliant Blue G-250 (C.B.B.) staining of the PVDF membranes is shown as a loading control. **Alt text:** Two-dimensional immunoblots compare wild type, *cgl160*, and *PAFF1* knockdown line 3.2. The holocomplex position contains markers of both sectors. A separate membrane-associated cF_1_ position shows cF_1_ subunit signals without a corresponding set of cFₒ signals.

We next investigated the soluble pool from which a cF_1_ module could be supplied to the membrane. Denaturing immunoblots of chloroplast stroma showed a four- to sixfold increase in cF_1_-α, cF_1_-β, cF_1_-γ, and cF_1_-δ in both *PAFF1* knockdowns (**Figure 8A and 8C**). A similar accumulation was observed in *cgl160*, whereas the four proteins remained near wild-type levels in *cgld11*. Native separation of the same fractions detected a cF_1_-β-containing complex that increased approximately fivefold in the *PAFF1* knockdowns and sevenfold in *cgl160*, but not in *cgld11* (**Figure 8B and 8C**).

**Figure 8.**
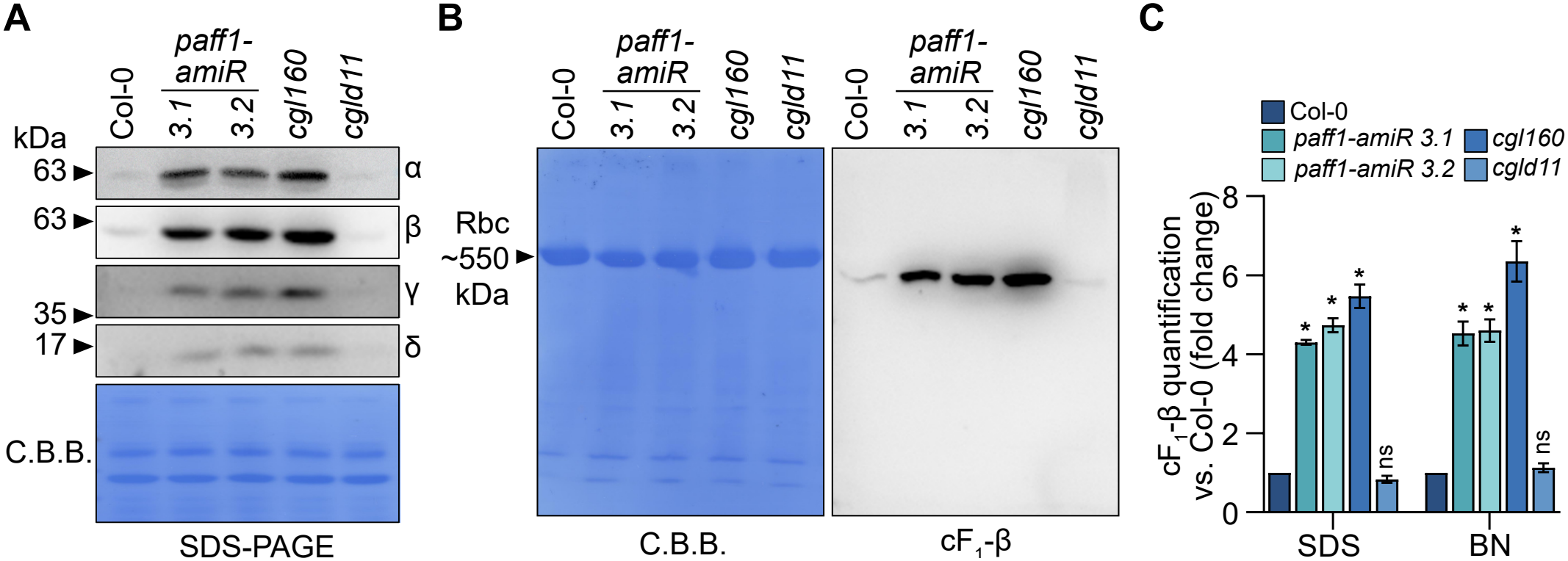
A stromal cF_1_ intermediate accumulates in *PAFF1* knockdown plants. **(A)** Enrichment of cF_1_ subunits in stromal extracts from rosette leaves of WT Col-0, *paff1-amiR 3.1*, *paff1-amiR 3.2*, *cgl160* and *cgld11* plants was assessed by SDS-PAGE and immunoblotting with antibodies against cF_1_-α, -β, -γ and -δ. **(B)** Enrichment of cF_1_-β in stromal extracts from the same genotypes was assessed by BN-PAGE and immunoblotting with an antibody against cF_1_-β. **(C)** Quantification of stromal cF_1_-β immunoblot signals after SDS-PAGE (three independent experiments) and BN-PAGE (four independent experiments). Signals were normalized to the corresponding WT values and are shown as means ± SEM. Statistical significance was assessed by two-way ANOVA followed by Dunnett’s multiple comparisons test. Asterisks indicate significant differences from WT (*P* < 0.05); ns, not significant. **Alt text:** Stromal immunoblots show stronger cF_1_ subunit signals in both *PAFF1* knockdowns and in *cgl160*. On native gels, cF_1_-β signals are about four- to fivefold higher in the knockdowns and about sixfold higher in *cgl160* than in wild type, with little change in *cgld11*.

**Figure 9.**
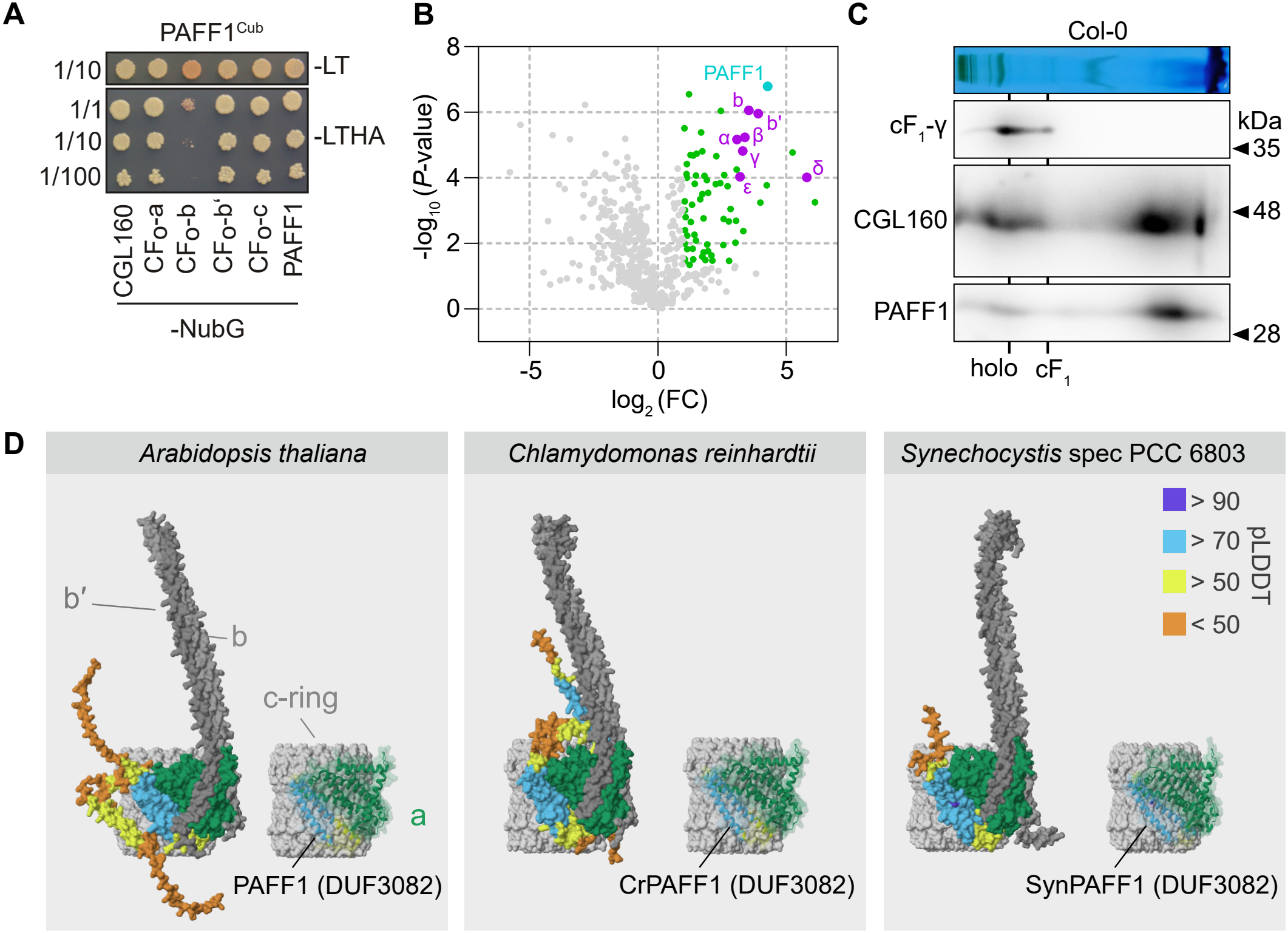
Association of PAFF1 with cF_1_F_o_ subunits. **(A)** PAFF1 interactions and homo-oligomerization were tested in split-ubiquitin assays. Yeast cells were co-transformed with PAFF1-Cub and one of the following NubG fusions: CGL160, cF_o_-a, cF_o_-b, cF_o_-b′, cF_o_-c or PAFF1. Co-transformants were first plated on permissive medium lacking Leu and Trp (-LT). Serial dilutions were then spotted onto selective medium additionally lacking His and Ade (-LTHA). **(B)** Co-immunoprecipitation was performed with a PAFF1N-specific antibody using solubilized thylakoid membranes from WT Col-0 plants. Thylakoid membranes from *paff1-amiR 3.2* plants served as a negative control. Co-immunoprecipitated proteins were digested with trypsin, and the resulting peptides were analyzed by LC-MS/MS. The volcano plot shows differential protein enrichment across three biological replicates. Each dot represents one protein. The x-axis shows relative enrichment in WT Col-0 compared with *paff1-amiR 3.2* (log_2_ fold change), and the y-axis shows statistical significance (−log_10_ *P-*value). cF_1_F_o_ subunits are shown in purple, PAFF1 in cyan. Green dots indicate proteins that were enriched in the wild-type Col-0 immunoprecipitate relative to the *paff1-amiR 3.2* control and met the following thresholds: log_2_(FC) > 1 and −log_10_(*P-*value) > 1.3. **(C)** Thylakoid membranes from WT Col-0 plants were solubilised with 1.5% (w/v) digitonin. Proteins were separated by BN-PAGE in the first dimension and SDS-PAGE in the second dimension. Following transfer to PVDF membranes, cF_1_-γ, CGL160 and PAFF1 were detected with specific antibodies. **(D)** AlphaFold 3 models of mature PAFF1 and DUF3082 homologs with the Fₒ sector of thylakoid ATP synthase from *Arabidopsis thaliana*, *Chlamydomonas reinhardtii*, and *Synechocystis* sp. PCC 6803. Left, mature PAFF1 modeled with subunit a (green), the c-ring (white), and peripheral stalk subunits b and b′ (gray). Right, the independently modeled DUF3082 region with subunit a and the c-ring. PAFF1/DUF3082 is colored by pLDDT, from low (orange) to high (purple), as indicated. **Alt text:** Yeast growth varies with the tested PAFF1 partner. The volcano plot shows enrichment of PAFF1 and several ATP synthase subunits in wild-type immunoprecipitates. Native blots reveal a weak PAFF1 signal near the holocomplex. In predicted structures from three species, DUF3082 helices lie alongside subunit a near the c-ring.

### PAFF1 transiently engages components of both ATP synthase sectors

The persistence of cF_1_-containing intermediates in PAFF1-deficient plants, together with the integral thylakoid localization of PAFF1, prompted us to test whether PAFF1 associates with components of the membrane sector. Pairwise interactions were examined using the split-ubiquitin system, with Arabidopsis PAFF1 fused at its C-terminus to Cub (pAMBV4-PAFF1) and NubG fusions of cF_o_-a (AtpI), cF_o_-b (AtpF), cF_o_-b′ (AtpG), cF_o_-c (AtpH), CGL160, or PAFF1. All cotransformants grew on SD-LT control medium, confirming maintenance of the bait and prey plasmids (**Figure 9A**). Growth on SD-LTHA reporter medium was observed for PAFF1 paired with each of the four cF_o_ subunits, CGL160, or PAFF1 itself. The cF_o_-b′ pairing elicited weaker growth than the other combinations but remained detectable at lower cell densities. These results support associations of PAFF1 with proteins implicated in cF_o_ formation and suggest that PAFF1 may also self-associate.

Because the split-ubiquitin assay detects only pairwise associations in a heterologous system, native PAFF1-containing protein assemblies were subsequently examined in thylakoid membranes. Endogenous PAFF1 was immunoprecipitated from digitonin-solubilized wild-type thylakoids, with extracts from *paff1-amiR 3.2*, in which the antigen was strongly depleted, serving as a negative control. Label-free mass spectrometry of three biological replicates identified PAFF1 as one of the most strongly enriched proteins (**Figure 9B; Supplementary Data Set 2**). All five cF_1_ subunits were co-enriched, together with cF_o_-b and cF_o_-b′, the two membrane-spanning components of the peripheral stalk. Each detected ATP synthase subunit exceeded a log_2_ enrichment of 3. Chloroplast ribosomal proteins were not enriched, arguing against the capture of nascent plastid translation products. No established ATP synthase assembly factor, including CGL160, was recovered reproducibly.

Co-immunoprecipitation established that PAFF1 associates with native ATP synthase-containing assemblies but did not reveal whether PAFF1 is a stable component of the mature enzyme or engages it only transiently. The native distribution of PAFF1 was therefore examined independently by two-dimensional BN/SDS-PAGE of digitonin-solubilized wild-type membranes. Only a minor fraction of PAFF1 overlapped with the ATP synthase holocomplex, whereas most PAFF1 migrated at lower apparent masses. CGL160 displayed a similarly limited overlap (**Figure 9C**).

To complement the native migration analysis with an independent estimate of protein stoichiometry, PAFF1 abundance was compared with that of ATP synthase subunits and known assembly factors (**Supplemental Figure 8, Supplementary Data Set 3**). Across 19 Arabidopsis green-tissue datasets compiled in PaxDB (Huang et al., 2026), PAFF1 was quantified in 14 datasets, with a median abundance of 77.8 ppm and a range of 0.6-306 ppm. Its median abundance was substantially lower to structural subunits such as cF_1_-γ (2,499 ppm; range, 199-7,383 ppm) and cF_o_-b′ (1,535 ppm; range, 531-4,688 ppm), but comparable to those of the assembly factors CGL160 (34.6 ppm), BFA1 (26.5 ppm), PAB (113 ppm), and CGLD11 (144 ppm). Together, the limited comigration with the holocomplex and the comparatively low abundance of PAFF1 support a transient, nonstoichiometric role in ATP synthase assembly.

The interaction analyses placed PAFF1 in the molecular environment of both ATP synthase sectors but did not resolve a specific membrane contact. To examine how PAFF1 might interact with the membrane sector, we modeled its association with F_o_ components from Arabidopsis, Chlamydomonas, and Synechocystis using AlphaFold 3 (**Figure 9D, Supplemental Figure 9**). In all three models, the two helices of the conserved PAFF1 DUF3082 domain fit into a groove in subunit cF_o_-a adjacent to the c-ring, suggesting a shared mode of interaction across these lineages. In conclusion, these predictions nominate the cF_o_-a/c-ring region as a conserved candidate contact site for DUF3082 of PAFF1 in cyanobacteria, algae and land plants.

### PAFF1 function is conserved in Chlamydomonas

The occurrence of PAFF1 homologs in chlorophytes allowed us to test whether sequence conservation across the green lineage is accompanied by conservation of its function in ATP synthase biogenesis. The Chlamydomonas homolog is encoded by *Cre03.g167400*, hereafter designated *CrPAFF1*. Fluorescently tagged CrPAFF1 in strain CSI_LW03G4 of the CLiP collection was localized to the chloroplast (Wang et al., 2023), consistent with a role in chloroplast ATP synthase biogenesis. To examine this role genetically, we disrupted CrPAFF1 using a Cas9 ribonucleoprotein and a donor cassette introducing stop codons in all three reading frames (**Supplemental Figure 10A**). Sequence analysis placed the insertion, together with adjacent plasmid-derived DNA, within the first third of exon 1 (**Supplemental Figure 10B, C and D**). The recovered mutant was crossed once to wild type, and an F1 progeny strain carrying the disrupted locus, *crpaff1*, was used for phenotypic analysis. Under mixotrophic growth, serial dilutions of *crpaff1* formed markedly fewer colonies than wild type and closely resembled the ATP synthase-deficient *atpB* strain (**Figure 10A**).

**Figure 10.**
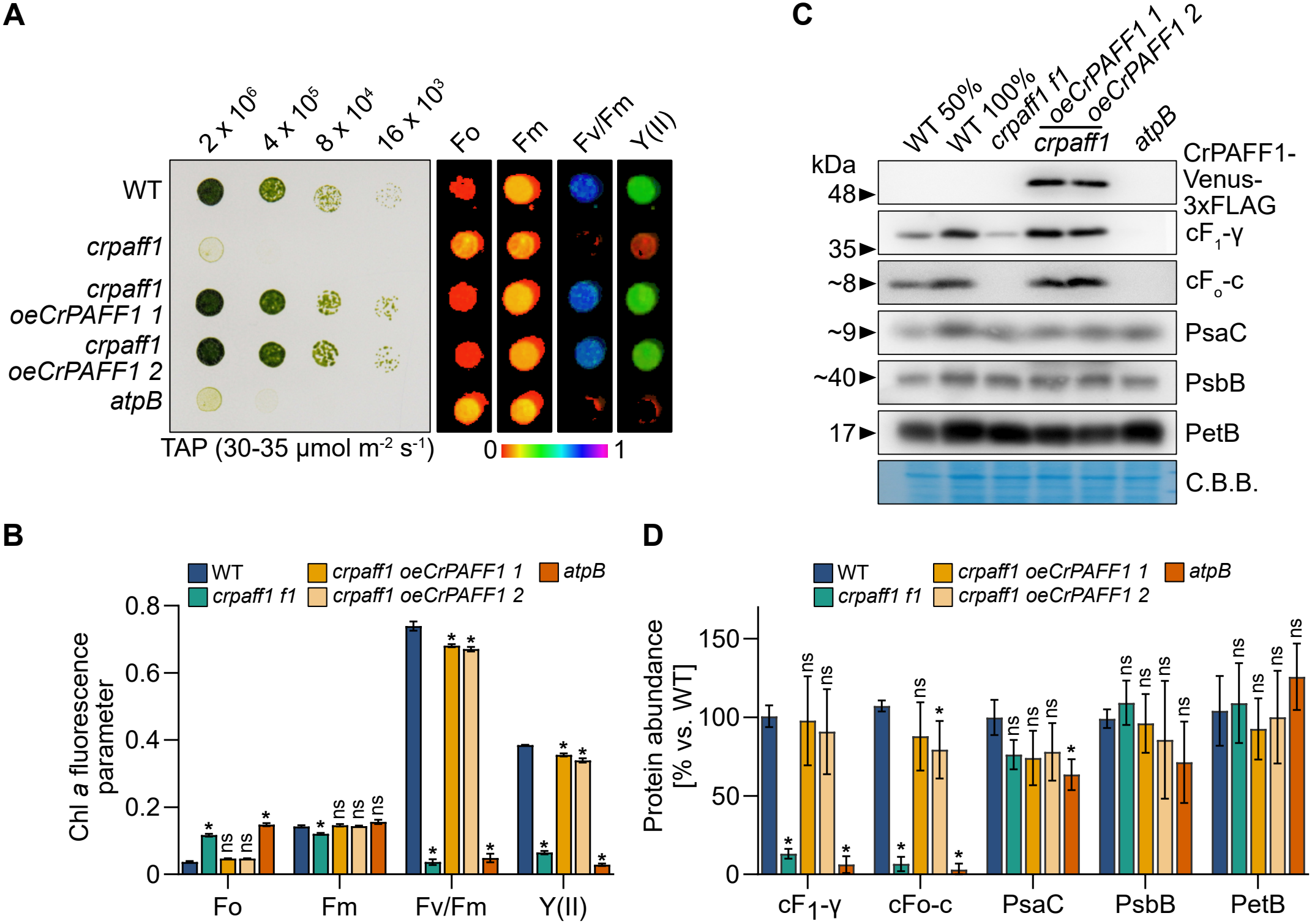
PAFF1 function is conserved in *Chlamydomonas reinhardtii*. **(A)** Growth and chlorophyll *a* fluorescence parameters of WT, the *crpaff1 f1* mutant, two independent complemented strains (*crpaff1 f1 oeCrPAFF1 1* and *2*) and an *atpB* mutant. Aliquots (5 µL) of serially diluted cell suspensions were spotted onto TAP agar and grown for 4 days at 30-35 µmol photons m^-2^ s^-1^. Cell densities (cells mL^-1^) are indicated above the image. Fo, Fm, Fv/Fm and Y(II) were measured using a Hexagon Imaging-PAM system (Walz) and are displayed on a rainbow color scale from 0 to 1. **(B)** Quantification of Fo, Fm, Fv/Fm and Y(II). For Y(II), cells were illuminated for 6 min at 43 µmol photons m^-2^ s^-1^. Data are means ± SEM (n = 4). **(C)** Immunoblot analysis of CrPAFF1-Venus-3xFLAG and subunits of the major thylakoid membrane complexes. The fusion protein was detected with anti-GFP antiserum, and cF_1_-γ, cF_o_-c, PsaC, PsbB and PetB were detected with subunit-specific antisera. Samples corresponding to 2 µg of whole-cell protein represent 100% loading. Coomassie Brilliant Blue G-250 (C.B.B.) staining of a PVDF membrane is shown as a loading control. **(D)** Quantification of the indicated thylakoid complex subunits relative to WT. Data are means ± SEM (n = 5-9). In (B) and (D), statistical significance was assessed by two-way ANOVA followed by Dunnett’s multiple comparisons test. Asterisks indicate significant differences from WT (*, *P* < 0.05); ns, not significant. **Alt text:** On plates, the Chlamydomonas *paff1* and *atpB* mutants show poor growth and low PSII yields, but high Fo values. Both complemented *paff1* strains recover growth and approach wild-type PSII yields. Immunoblots and quantification display strong depletion of ATP synthase subunits γ and c in the mutant and recovery in both complemented strains.

To establish that the phenotype resulted from loss of CrPAFF1, we introduced a genomic *CrPAFF1-Venus-3xFLAG* construct (pLM005-Cre03.g167400-Venus-3xFLAG) obtained from the CLiP library into *crpaff1* (Wang et al., 2023). Two independently recovered transformants accumulated the tagged protein and restored growth almost to the wild-type level (**Figure 10A**). Photosynthetic performance also largely recovered in both complemented strains (**Figure 10B**). Dark-adapted Fo increased from 0.037 ± 0.002 in the wild type to 0.117 ± 0.003 in *crpaff1* and 0.148 ± 0.004 in *atpB*, whereas Fm varied little among genotypes. In both complemented strains, Fo was close to the wild-type value (0.047 ± 0.001). In *crpaff1*, Fv/Fm and Y(II) decreased to 0.037 ± 0.007 and 0.065 ± 0.004, respectively, compared with 0.740 ± 0.012 and 0.385 ± 0.001 in the wild type. Both parameters were similarly reduced in *atpB*. In the two complemented strains, Fv/Fm recovered to 0.681 ± 0.004 and 0.671 ± 0.006, and Y(II) recovered to 0.356 ± 0.004 and 0.340 ± 0.006, respectively. Immunoblotting linked these growth and photosynthetic defects to chloroplast ATP synthase accumulation. In *crpaff1*, the cF_1_-γ and cF_o_-c signals were reduced to 13 ± 1% and 7 ± 2% of wild type, respectively (**Figure 10C and D**). By contrast, PsaC, PsbB, and PetB did not show a comparable depletion, indicating that PSI, PSII and Cyt *b_6_f* complexes were not broadly lost. Expression of *CrPAFF1-Venus-3xFLAG* restored cF_1_-γ to 95 ± 9% and cFo-c to 84 ± 8% of wild type.

In summary, rescue of ATP synthase levels, together with recovery of growth and photosynthetic yield in two independent complements, establishes a specific requirement for CrPAFF1 in accumulation of the algal enzyme.

## Discussion

### Plants lacking PAFF1 exhibit a characteristic cF_1_F_o_ deficiency phenotype

Chloroplast ATP synthase converts the *pmf* generated by photosynthetic electron transport into ATP primarily for carbon assimilation but also for other metabolic processes. Understanding how the enzyme assembles matters because its abundance determines not only the capacity for ATP production but also the rate at which protons leave the lumen, with consequences for photosynthetic electron transport and photoprotection (Kanazawa and Kramer, 2002; Schöttler et al., 2015).

We identified PAFF1 as an integral thylakoid protein enriched in stroma lamellae fractions that also contain the ATP synthase (**Figures 1 and 2**). Loss of PAFF1 retards growth and produces a photosynthetic phenotype characteristic of ATP synthase deficiency (**Figures 3 and 4**), as reported for the Arabidopsis assembly mutants *bfa1*, *cgl160* and *cgld11* and for tobacco lines depleted of structural ATP synthase subunits (Rott et al., 2011; Rühle et al., 2014; Grahl et al., 2016; Zhang et al., 2018). Lower thylakoid proton conductivity and higher *pmf* were accompanied by lower PSII operating efficiency [Y(II)] and increased regulated energy dissipation [Y(NPQ)], while F_v_/F_m_ remained close to wild type in most lines (**Figures 4**). In tobacco, ATP synthase depletion restricts electron transport through Cyt *b_6_f* by increasing lumen acidification (Rott et al., 2011). The response in the *paff1* allelic series is consistent with the same mechanism. Restricted proton efflux would favor ΔpH-dependent quenching and photosynthetic control at Cyt *b_6_f*. The moderate decrease in the PSI marker PsaC, also observed in *cgl160* and *cgld11*, contrasts with the selective depletion of both ATP synthase sectors (**Figure 5**) and can be due to secondary responses rather than a broad defect in thylakoid complex biogenesis.

Plants retaining only 5% to 8% of wild-type PAFF1 showed reduced growth and lower ATP synthase subunit abundance (**Figures 3 and 5**). Both defects were more pronounced in lines with no detectable PAFF1. These plants reached approximately 5% of wild-type rosette fresh weight but retained 10% to 30% of wild-type levels of representative subunits from both sectors (**Figures 3D and 5B**). The *PAFF1* knockdowns resembled *cgl160* and *cgld11* in growth, whereas the *paff1* knockouts were more severely stunted under the same conditions. The comparison with *cgl160* is particularly informative because CGL160 also acts in cFₒ assembly, where it promotes c-ring formation (Rühle et al., 2014; Reiter et al., 2023). Despite their severe growth defect, *paff1* knockouts could complete their life cycle under photoautotrophic conditions, whereas soil-grown *pab* mutants failed to flower or set seed (Mao et al., 2015).

### Molecular function of PAFF1 in cF_1_F_o_ assembly

PAFF1 was enriched in stroma lamellae fractions containing cF_1_F_o_ (**Figure 2**), and split-ubiquitin assays supported its association with cF_o_ subunits (**Figure 9A**). Structural models from three lineages place the two conserved DUF3082 helices in a groove in subunit cF_o_-a adjacent to the c-ring (**Figure 9D**). In this position, PAFF1 could stabilize subunit cF_o_-a during its incorporation into cF_o_ or temporarily shield an interaction surface until its assembly partners are in place. Either mechanism would favor maturation of a membrane intermediate competent to join cF_1_. Two-dimensional PAGE did not reveal a discrete cFₒ intermediate that accumulated in the *PAFF1* knockdowns (**Figure 7**). If such an intermediate forms, it may be too transient or unstable to detect.

Consistent with impaired incorporation of cF_1_ into the holocomplex, stromal cF_1_ accumulated to approximately five times wild-type levels in *PAFF1* knockdowns, whereas the thylakoid-associated cF_1_ intermediate was less affected than the holocomplex (**Figures 6 and 8**). Stromal cF_1_ also accumulated in *cgl160* despite near-wild-type PAFF1 abundance. This similar phenotype could arise from defects at distinct steps. CGL160 promotes cF_1_ recruitment (Reiter et al., 2023), whereas PAFF1 may promote maturation of the cF_o_ intermediate that receives cF_1_. The partial reduction of CGL160 in *PAFF1* knockdowns may also contribute to stromal cF_1_ accumulation (**Supplemental Figure 4E**). cF_1_ subunits co-immunoprecipitated with PAFF1, and a fraction of PAFF1 co-migrated with the holocomplex (**Figures 9B and C**). Although PAFF1 was detected in a CGL160 pull-down (Reiter et al., 2023), CGL160 was not reproducibly recovered in PAFF1 immunoprecipitates, providing limited support for a stable complex between the two factors. Taken together, our data support a model in which PAFF1 primarily facilitates the incorporation of subunit cFₒ-a into cFₒ, thereby promoting subsequent joining of cF_1_ to cF_o_ and formation of the holocomplex.

### Identification of a membrane-associated cF_1_ intermediate

We identified a thylakoid-associated cF_1_ intermediate containing α, β, γ, and ε, with no discrete co-migrating signal for cFₒ subunits (**Figure 6 and 7**). Its composition fits the model proposed by Zhang et al. (2020), in which α/β heterodimers assemble around membrane-associated γ/ε. Notably, the accumulation of stromal cF_1_ in *cgl160* and the *PAFF1* knockdowns (**Figures 8**) was not accompanied by a corresponding increase in the thylakoid-associated intermediate (**Figures 6B**). This suggests that the abundance of the membrane-associated pool is not simply determined by the supply of stromal cF_1_. One possibility is that a distinct thylakoid tether provides a limited number of binding sites for cF_1_. The persistence of the intermediate in both mutant backgrounds (**Figure 6 and 7**) argues against CGL160 or PAFF1 serving as the obligatory tether and supports a distinction between initial membrane association and subsequent joining to cFₒ. The intermediate could therefore assemble at the thylakoid membrane, as proposed by Zhang et al. (2020), or assemble in the stroma and subsequently be recruited to the membrane by an as-yet-unidentified tethering protein.

### Evolutionary conservation of thylakoid ATP synthase assembly factors

The Chlamydomonas experiments extend the functional evidence for PAFF1 beyond land plants. Disruption of *CrPAFF1* selectively reduced the accumulation of representative subunits from both ATP synthase sectors, and two independent complementation strains restored their abundance together with growth and photosynthetic performance (**Figure 10**). This rescue links the physiological phenotype to ATP synthase deficiency and supports a conserved role for PAFF1 in ATP synthase biogenesis in Chlamydomonas and Arabidopsis.

PSII photoinhibition could contribute to the pronounced decline in dark-adapted Fv/Fm in *crpaff1*, a phenotype not observed to the same extent in the Arabidopsis mutants (**Figure 4B**). However, the decline in *crpaff1* primarily reflected an increase in Fo rather than a decrease in Fm (**Figure 10B**). In Chlamydomonas, nonphotochemical reduction of the plastoquinone pool in darkness could be enhanced by changes in energy and redox metabolism associated with ATP synthase deficiency. This could leave a larger fraction of PSII centers closed after dark adaptation, elevating Fo and lowering Fv/Fm without necessarily requiring PSII photodamage. Notably, the ATP synthase mutant *atpB* showed the same pattern of elevated Fo and strongly reduced Fv/Fm and Y(II). The similar PSII phenotypes of *crpaff1* and *atpB* support the interpretation that impaired PSII function in *crpaff1* is a secondary consequence of ATP synthase deficiency.

PAFF1 is one of four assembly factors in this comparison with homologs in both Arabidopsis and Chlamydomonas, alongside CGL160, CGLD11, and PAB (**Figure 11A**). The F_1_ assembly factors show distinct distributions. No supported matches were identified for CGLD11 or PAB in Synechocystis, whereas a BFA1 homolog was found in Synechocystis but not in Chlamydomonas (Grahl et al., 2016; Zhang et al., 2018). For F_o_, the role of the CGL160/Atp1 family in c-ring formation provides a functional link between cyanobacterial and chloroplast ATP synthase assembly (Rühle et al., 2014; Reiter et al., 2023). The presence of a PAFF1 homolog in Synechocystis, with conservation concentrated in DUF3082, raises the possibility that its role in Fₒ assembly also predates the origin of chloroplasts.

**Figure 11.**
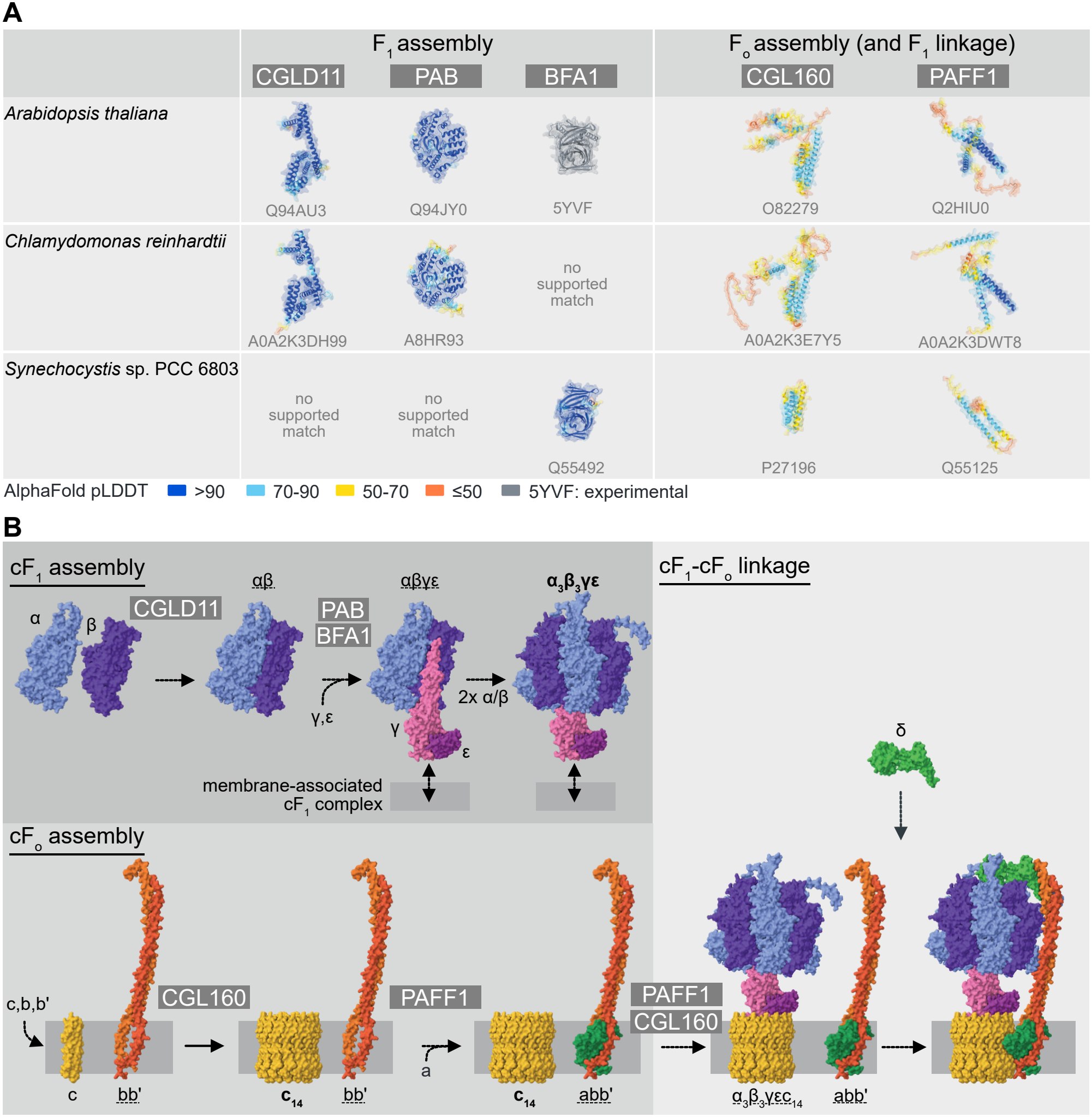
Conservation of thylakoid ATP synthase assembly factors and proposed assembly pathway. **(A)** Comparison of F_1_ and F_o_ assembly factor homologs in *Arabidopsis thaliana*, *Chlamydomonas reinhardtii*, and *Synechocystis* sp. PCC 6803. AlphaFold models are colored by per-residue confidence (pLDDT). The experimental structure of Arabidopsis BFA1 (PDB 5YVF) is shown in gray. **(B)** Working model of cF_1_ and cF_o_ assembly. CGLD11, PAB, and BFA1 assist cF_1_ assembly, and CGL160 promotes c-ring formation. PAFF1 is proposed to facilitate incorporation of subunit a into the cF_o_ module, enabling subsequent cF_1_ incorporation and completion of the holocomplex. Intermediates, which have not been identified in vivo, are underlined. **Alt text:** A comparison of structures and models shows CGL160 and PAFF1 homologs in Arabidopsis, Chlamydomonas, and Synechocystis. A schematic representation shows separate cF_1_ and cFₒ assembly steps and their proposed joining. CGL160 is placed at c-ring formation, PAFF1 at subunit-a incorporation, and δ at the final step in the model.

### Updated model of chloroplast ATP synthase assembly

The updated model incorporates two findings from this study. PAFF1 is a cF_o_ assembly factor, and a thylakoid-associated cF_1_ intermediate persists when holocomplex accumulation is impaired (**Figure 11B**). CGLD11/BFA3, PAB, and BFA1 promote F_1_ assembly, whereas CGL160 promotes c-ring formation and F_1_ recruitment (Rühle et al., 2014; Mao et al., 2015; Grahl et al., 2016; Zhang et al., 2016; Reiter et al., 2023). We propose that PAFF1 facilitates cF_o_-a incorporation into an cF_o_ assembly intermediate whose composition has yet to be established. By analogy with the bacterial assembly model, Figure 11B depicts an a-b-b′ module joining a c-ring-bound cF_1_ intermediate, with δ incorporated as the holocomplex is completed (Deckers-Hebestreit, 2013; Hilbers et al., 2013). Co-immunoprecipitation and native co-migration place PAFF1 in association with F_1_-containing assemblies (**Figure 9**), but do not distinguish direct contact with F_1_ from association through F_o_ components. In this model, defective incorporation of subunit cF_o_-a limits productive joining of stromal cF_1_ to cF_o_ without preventing initial cF_1_ association with the thylakoid.

In summary, our findings identify PAFF1 as a cFₒ assembly factor that promotes membrane-sector maturation and thereby supports efficient formation of the chloroplast ATP synthase holocomplex. The shared requirement for PAFF1 in Arabidopsis and Chlamydomonas, together with the conservation of auxiliary factors for both sectors (**Figure 11A**), points to a deeply conserved core pathway for chloroplast ATP synthase assembly across the green lineage.

## Author Contributions

V.P., K.F.-K., J.M., D.L., and T.R. designed research. V.P., B.R., L.R., S.S., E.A.-S., and T.R. carried out, analyzed and interpreted experiments. V.P. and T.R. prepared the article. T.R. supervised the whole study.

## Acknowledgments

We thank Kira Steiner, Lisa Schartz, Bianca Sammer, Saskia Nadal, and Pascal Stümpfl for excellent technical assistance.

## Data availability statement

The RNA sequencing data generated for this study are available in the NCBI BioProject database under accession PRJNA1578662. The total leaf proteomics and PAFF1 co-immunoprecipitation mass spectrometry datasets are available through PRIDE under accessions PXD089194 and PXD089200, respectively. Additional data supporting the findings are provided in the Supplementary Data.

