## Supplemental Figures and Tables for "A conserved thylakoid protein promotes chloroplast ATP synthase assembly in green algae and land plants"

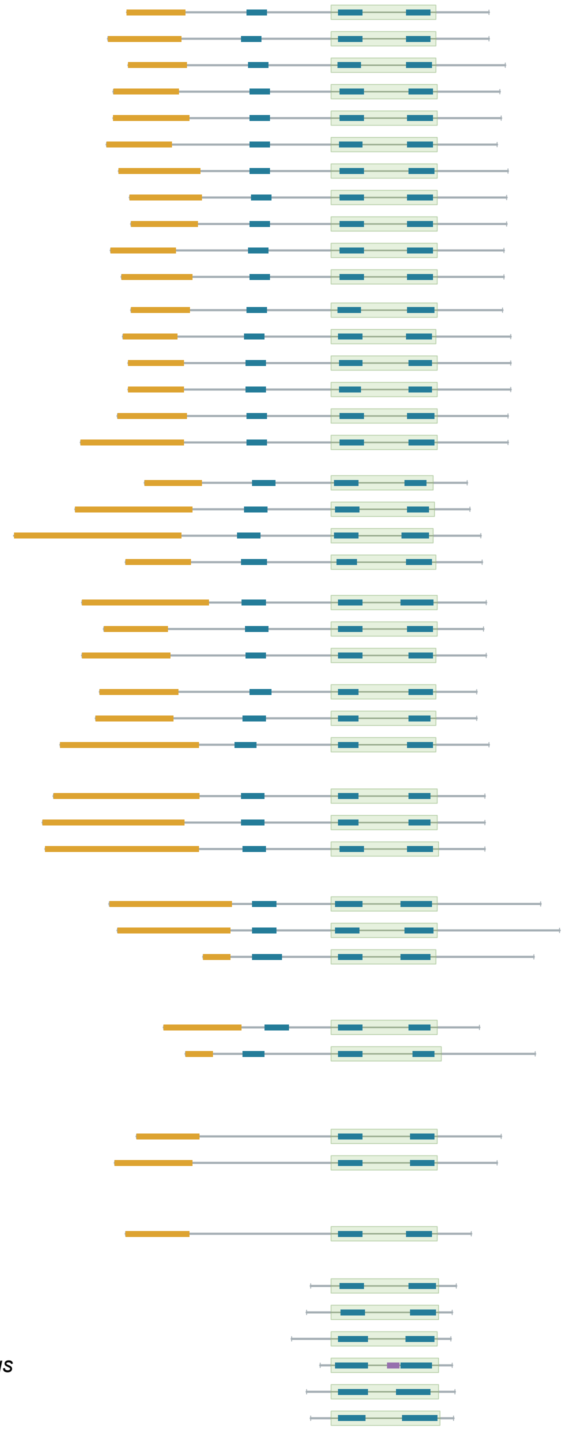

| | Species | Protein architecture | TP aa | DUF3082 aa | Protein aa |
| --- | --- | --- | --- | --- | --- |
| Eudicots | *Arabidopsis thaliana* | | 43 | 77 | 266 |
| | *Brassica oleracea* | | 54 | 77 | 280 |
| | *Glycine max* | | 43 | 77 | 277 |
| | *Solanum lycopersicum* | | 48 | 78 | 284 |
| | *Solanum tuberosum* | | 56 | 78 | 285 |
| | *Prunus persica* | | 48 | 78 | 287 |
| | *Populus trichocarpa* | | 60 | 78 | 286 |
| | *Vitis vinifera* | | 53 | 78 | 277 |
| | *Citrus × clementina* | | 49 | 78 | 276 |
| | *Malus domestica* | | 48 | 78 | 289 |
| | *Manihot esculenta* | | 52 | 78 | 281 |
| Monocots | *Oryza sativa* | | 43 | 78 | 273 |
| | *Zea mays* | | 40 | 77 | 285 |
| | *Triticum aestivum* | | 41 | 78 | 281 |
| | *Hordeum vulgare* | | 41 | 78 | 281 |
| | *Musa acuminata* | | 51 | 78 | 287 |
| | *Ananas comosus* | | 76 | 78 | 314 |
| Lycophytes | *Selaginella moellendorffii* | | 42 | 75 | 237 |
| | *Selaginella lepidophylla* | | 86 | 76 | 290 |
| | *Diphasiastrum complanatum* | | 123 | 75 | 343 |
| | *Isoetes taiwanensis* | | 48 | 77 | 262 |
| Ferns | *Ceratopteris richardii* | | 93 | 78 | 297 |
| | *Adiantum capillus-veneris* | | 47 | 78 | 279 |
| | *Azolla filiculoides* | | 65 | 77 | 297 |
| Mosses | *Physcomitrium patens* | | 58 | 77 | 277 |
| | *Ceratodon purpureus* | | 57 | 77 | 280 |
| | *Sphagnum jensenii* | | 102 | 77 | 315 |
| Liverworts | *Marchantia polymorpha* | | 107 | 78 | 317 |
| | *Marchantia paleacea* | | 104 | 78 | 325 |
| | *Riccia sorocarpa* | | 113 | 79 | 323 |
| Chlorophyceae | *Chlamydomonas reinhardtii* | | 90 | 78 | 317 |
| | *Volvox carteri* | | 83 | 78 | 325 |
| | *Monoraphidium neglectum* | | 20 | 77 | 243 |
| Trebouxiophyceae | *Coccomyxa subellipsoidea* | | 57 | 78 | 232 |
| | *Chlorella sorokiniana* | | 20 | 81 | 257 |
| Diatoms | *Phaeodactylum tricornutum* | | 46 | 78 | 268 |
| | *Thalassiosira pseudonana* | | 57 | 78 | 281 |
| Red algae | *Cyanidioschyzon merolae* | | 47 | 78 | 254 |
| Cyanobacteria | *Synechocystis* sp. PCC 6803 | | 0 | 79 | 107 |
| | *Synechococcus elongatus* | | 0 | 79 | 107 |
| | *Prochlorococcus marinus* | | 0 | 78 | 117 |
| | *Thermosynechococcus vestitus* | | 0 | 79 | 97 |
| | *Nostoc punctiforme* | | 0 | 79 | 109 |
| | *Anabaena* sp. FACHB-709 | | 0 | 80 | 105 |

**Supplemental Figure 1. PAFF1 conservation in photosynthetic autotrophs.**

Predicted domain architecture of PAFF1 homologs from land plants, green and red algae, diatoms, and cyanobacteria, aligned at the start of the conserved DUF3082 domain. Orange denotes chloroplast transit peptides (TP), blue transmembrane (TM) helices, green DUF3082, and purple an interfacial segment. The columns on the right give transit peptide, DUF3082, and total protein lengths in amino acids (aa). Sequence identifiers are provided in Supplemental Table 3.

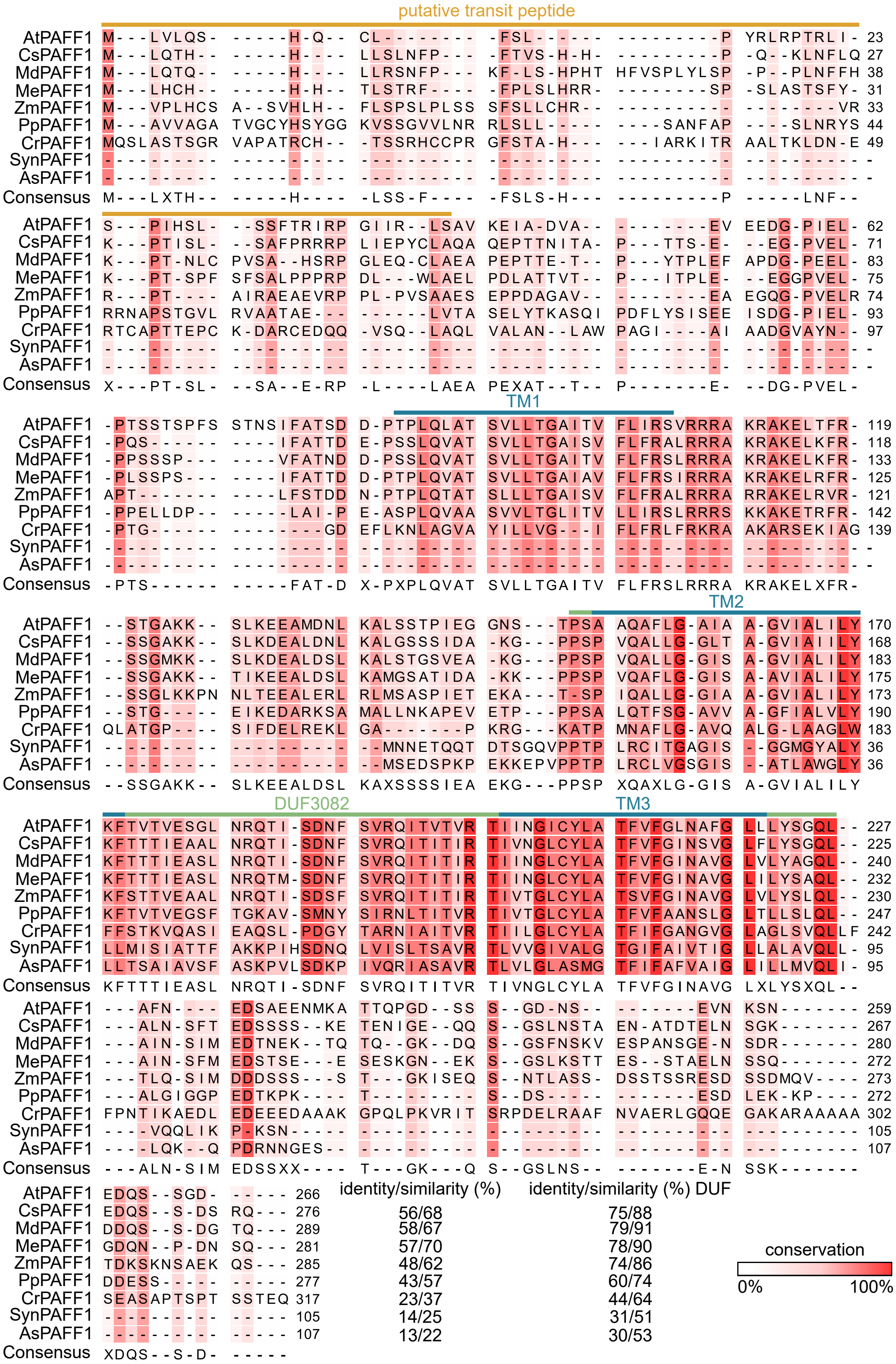



**Supplemental Figure 2. Sequence alignment of PAFF1 and related proteins from the green lineage and cyanobacteria.**

AtPAFF1 (*Arabidopsis thaliana*) was aligned with related sequences from *Citrus sinensis* (CsPAFF1), *Malus domestica* (MdPAFF1), *Manihot esculenta* (MePAFF1), *Zea mays* (ZmPAFF1), *Physcomitrium patens* (PpPAFF1), *Chlamydomonas reinhardtii* (CrPAFF1), *Synechocystis* sp. PCC 6803 (SynPAFF1), and *Anabaena* sp. (AsPAFF1) using CLC Main Workbench. The AtPAFF1 cTP and transmembrane regions predicted by DeepTMHMMv2, and the DUF3082 domain are indicated by orange, blue and green bars, respectively. Sequence identifiers are provided in Supplemental Table 3. Sequence conservation is represented by a color gradient from white (low conservation) to red (high conservation). Sequence identity and similarity relative to AtPAFF1 are given as percentages at the end of each sequence. Values were calculated separately for the full-length sequences excluding the cTP predicted by TargetP v2 and for the DUF3082 domain using pairwise alignments generated with EMBOSS Needle and the EBLOSUM62 substitution matrix.

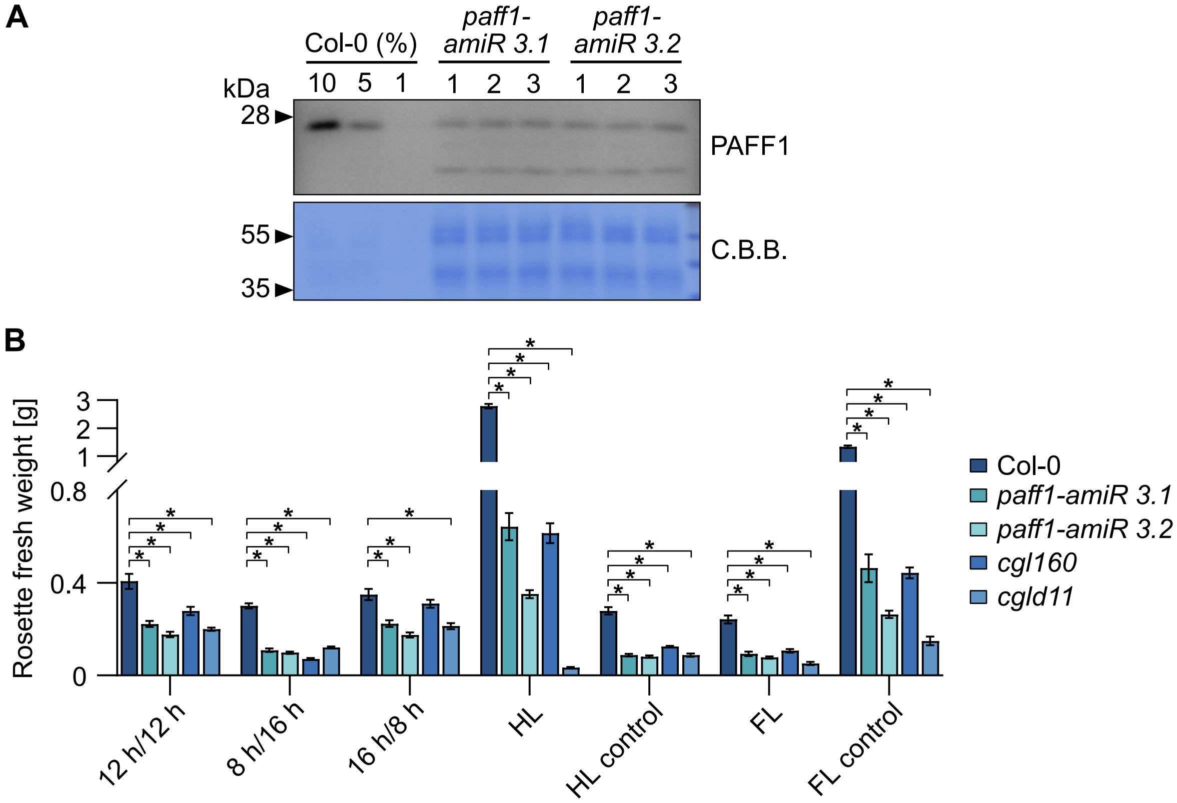


**Supplemental Figure 3. Residual PAFF1 abundance and growth of *paff1* knockdown lines under different light regimes.**

**(A)** Immunoblot analysis of residual PAFF1 abundance in the *paff1-amiR 3.1* and *3.2* lines. Thylakoid samples from three individual plants per line, each corresponding to 2.5 µg chlorophyll, were separated by SDS-PAGE alongside wild-type Col-0 dilutions corresponding to 10%, 5% and 1% of this amount. PAFF1 was detected using a PAFF1-specific antibody. Coomassie Brilliant Blue G-250 (C.B.B.) staining of the PVDF membrane is shown as a loading control.

**(B)** Rosette fresh weight of WT, *paff1 3.1* and *3.2* knockdown plants, as well as *cgl160* and *cgld11* mutants grown under different light regimes. Plants were grown at 80-100 µmol photons $m^{-2}$ $s^{-1}$ under 12-h light/12-h dark, 8-h light/16-h dark or 16-h light/8-h dark cycles. Additional treatments comprised high light (HL; 1000 µmol photons $m^{-2}$ $s^{-1}$, 12-h light/12-h dark) and fluctuating light (FL; repeated cycles of 5 min at 50 µmol photons $m^{-2}$ $s^{-1}$ and 1 min at 500 µmol photons $m^{-2}$ $s^{-1}$ during a 12-h light period, followed by 12 h of darkness). Corresponding control plants were grown under the same light source used for the HL and FL treatments, but at 100 µmol photons $m^{-2}$ $s^{-1}$ under a 12-h light/12-h dark cycle (HL control and FL control). Bars and error bars represent means ± SEM for 8-13 plants per genotype. Statistical significance was assessed by two-way ANOVA followed by Dunnett’s multiple comparisons test, comparing each mutant genotype with WT under the corresponding growth condition. Asterisks indicate significant differences from WT (*, $P < 0.05$); ns, not significant.

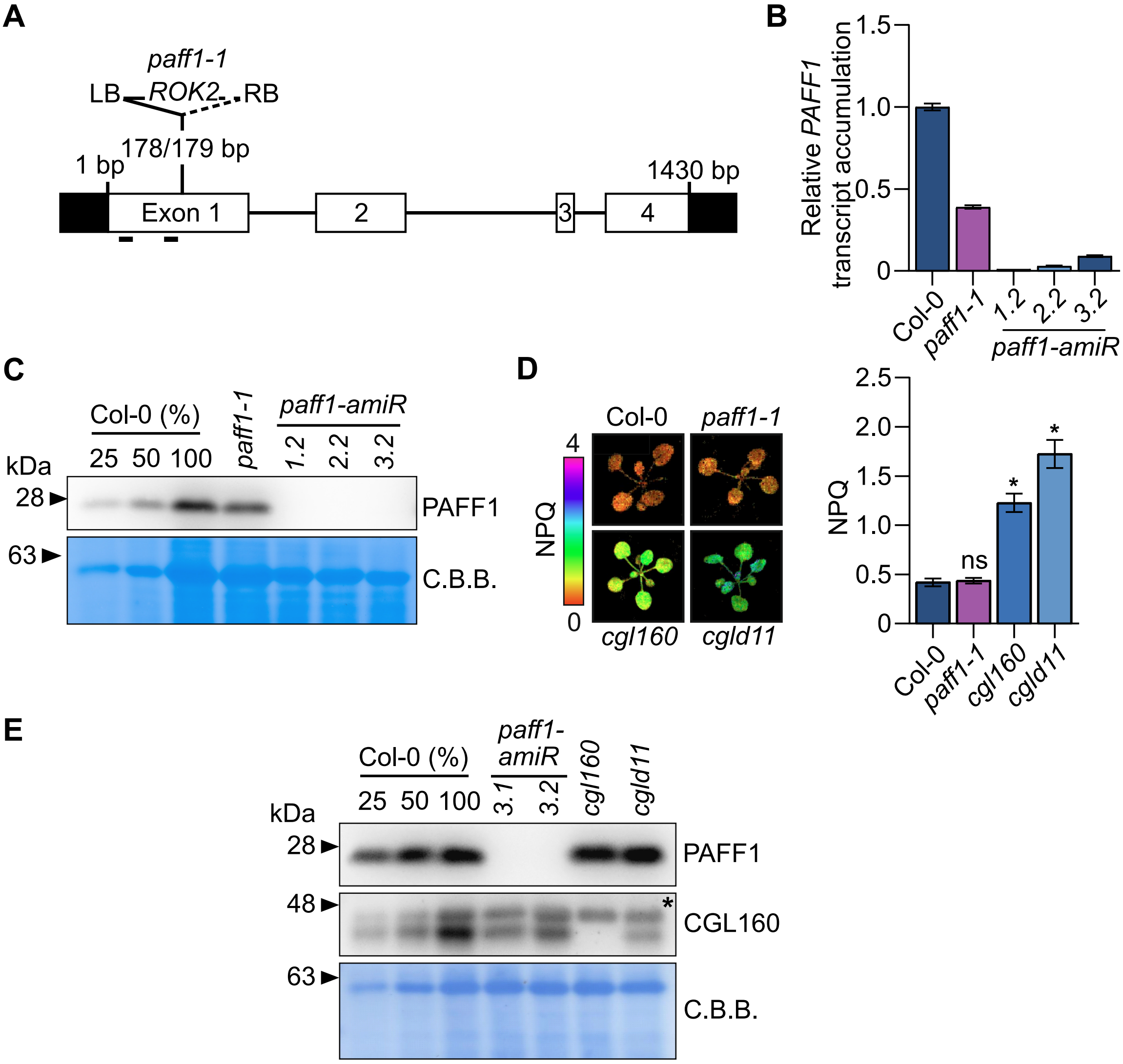


**Supplemental Figure 4. Characterization of the T-DNA insertion line *paff1-1*, and assessment of PAFF1 and CGL160 abundance in *PAFF1* knockdown lines.**

**(A)** Structure of the *Arabidopsis PAFF1* gene and position of the T-DNA insertion in *paff1-1*. Exons are shown as numbered white boxes, introns as connecting black lines and UTRs as black rectangles. The position and orientation of the T-DNA insertion are indicated, with its left and right borders labeled LB and RB, respectively. The T-DNA is not drawn to scale. Black bars indicate qPCR primer binding sites.

**(B)** Quantification of *PAFF1* transcript abundance by qPCR, normalised to *RCE1* (*AT4G36800*). Data are means and SEM of three technical replicates.

**(C)** Immunoblot analysis of PAFF1 in total leaf protein extracts from *paff1-1*, *paff1-amiR 1.2*, *paff1-amiR 2.2* and *paff1-amiR 3.2*. Samples corresponding to 2 mg fresh weight were separated by SDS-PAGE alongside WT samples corresponding to 25%, 50% and 100% of this amount. Following transfer to PVDF membranes, PAFF1 was detected using a specific antibody. Coomassie Brilliant Blue G-250 (C.B.B.) staining is shown as a loading control.

**(D)** NPQ measurements of Col-0, *paff1-1*, *cgl160* and *cgld11* plants. Light induction measurements were conducted with greenhouse-grown plants shifted for 3h to ~400 µmol photons $m^{-2}$ $s^{-1}$. Images of NPQ were recorded 100 seconds after light induction (145 µmol photons $m^{-2}$ $s^{-1}$) using an Imaging-PAM system and are displayed on a color scale from red (= 0) to purple (= 4). NPQ values determined from rosette leaves were quantified from four independent plants (average ± standard deviation, n = 4). Statistical significance was assessed by one-way ANOVA followed by Dunnett’s multiple comparisons test, comparing each mutant genotype with WT. Asterisks indicate significant differences from WT (*, $P < 0.05$); ns, not significant.

**(E)** Total leaf protein extracts from WT, *paff1-amiR 3.1* and *3.2* knockdown plants, as well as *cgl160* and *cgld11* mutants, corresponding to 2 mg fresh weight, were separated by SDS-PAGE alongside wild-type dilutions corresponding to 25%, 50% and 100% of this amount. PAFF1 and CGL160 were detected using specific antibodies. The asterisk indicates a non-specific signal. C.B.B. staining of the PVDF membrane is shown as a loading control.

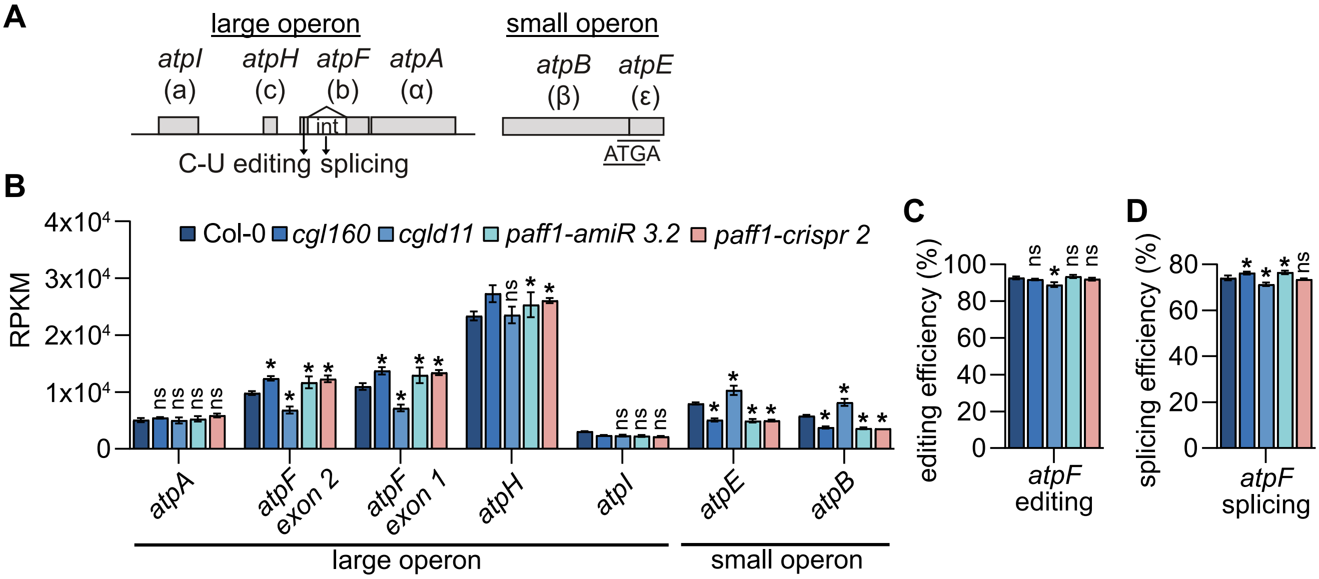


**Supplemental Figure 5. Transcript abundance and RNA processing of plastid-encoded ATP synthase genes.**

**(A)** Schematic representations of the large and small plastid operons encoding $cF_1F_o$ subunits. The *Arabidopsis atpF* transcript contains a C-to-U RNA editing site at position 92. In the dicistronic *atpB/E* transcript, the *atpB* stop codon overlaps with the *atpE* start codon, as indicated by the sequence ATGA.

**(B-D)** ChloroSeq analysis of plastid-encoded $cF_1F_o$ genes in WT Col-0, *cgl160*, *cgld11*, *paff1-amiR 3.2* and *paff1-crispr 2* plants.

**(B)** Exon coverage of *atpA*, *atpF* exons 1 and 2, *atpH*, *atpI*, *atpE* and *atpB*, expressed as Reads Per Kilobase per Million mapped reads (RPKM).

**(C)** Editing efficiency and

**(D)** splicing efficiency of the *atpF* transcript. Values represent means ± SEM (n = 4). Statistical significance was assessed by two-way ANOVA (B) or one-way ANOVA (C and D), followed by Dunnett’s multiple comparisons test. Asterisks indicate significant differences relative to WT (*, $P < 0.05$); ns, not significant.

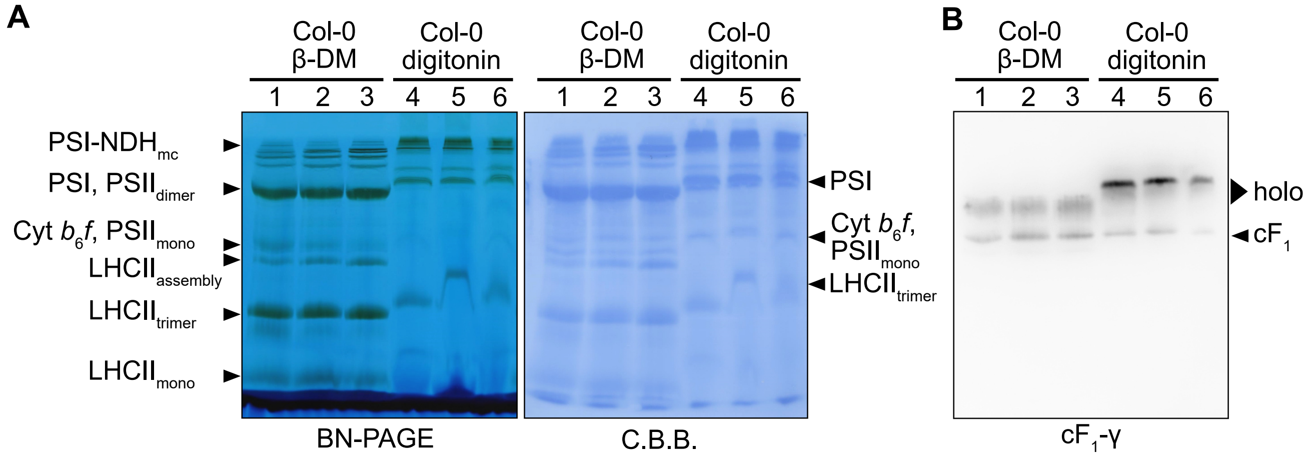


**Supplemental Figure 6. Optimization of the BN-PAGE protocol for resolving the $cF_1F_o$ holocomplex.**

**(A)** WT Col-0 thylakoid membranes were solubilized with 1% (w/v) *n*-dodecyl β-D-maltoside (lanes 1-3), 1.5% (w/v) digitonin (lanes 4-5) or 1% (w/v) digitonin (lane 6). The following preparation conditions were compared: lane 1, fresh thylakoids frozen immediately after solubilization; lane 2, frozen thylakoids loaded immediately after solubilization; lane 3, fresh thylakoids loaded immediately after solubilization, without freezing; lane 4, a thylakoid pellet corresponding to 200 µg chlorophyll solubilized in 200 µL buffer for 1 h at 4 °C; lane 5, a pellet corresponding to 200 µg chlorophyll solubilized in 400 µL buffer for 1 h at 4 °C; and lane 6, a pellet corresponding to 200 µg chlorophyll solubilized in 200 µL buffer for 10 min at RT. Samples corresponding to 10 µg chlorophyll were separated by BN-PAGE. The gel was stained with Coomassie Brilliant Blue G-250 (C.B.B.) to visualize complexes lacking chlorophyll-binding proteins.

**(B)** $cF_1$-containing complexes were detected by immunoblotting with a $cF_1$-γ-specific antibody. Bands were assigned to protein complexes according to previous studies. mc, megacomplex; mono, monomers; holo, holocomplex.

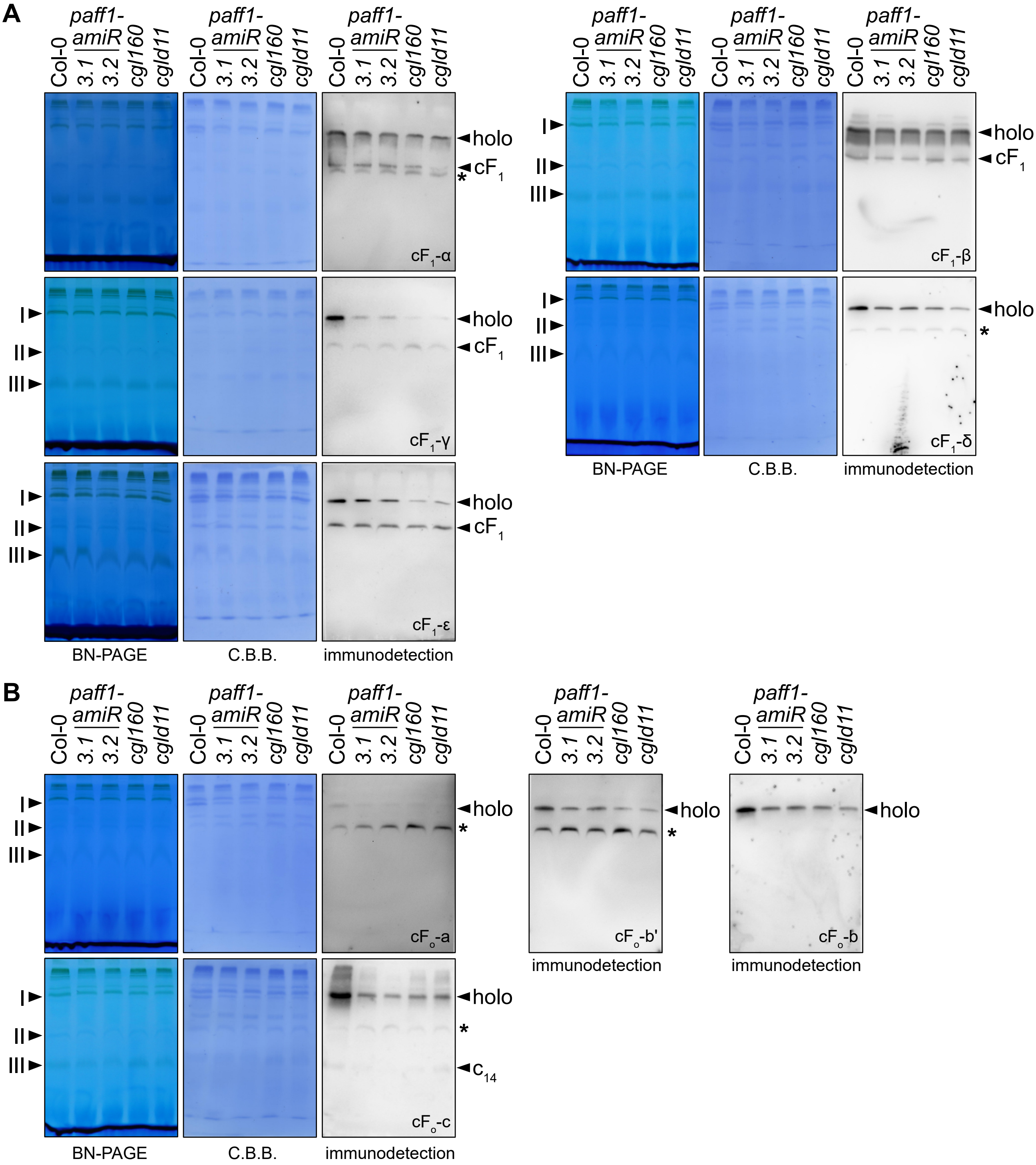


**Supplemental Figure 7. BN-PAGE analysis of $cF_1F_o$-containing complexes in WT and ATP synthase assembly mutants.**

Thylakoid samples from WT Col-0, *paff1-amiR 3.1*, *paff1-amiR 3.2*, *cgl160* and *cgld11*, corresponding to 10 µg chlorophyll, were solubilized with 1.5% (w/v) digitonin and separated by BN-PAGE. Proteins were denatured in the gels, transferred to PVDF membranes and probed with antibodies against

**(A)** $cF_1$ subunits (α, β, γ, δ and ε) and

**(B)** $cF_o$ subunits (a, b′, b, and c). Membranes were stained with Coomassie Brilliant Blue G-250 (C.B.B.) to visualise complexes lacking chlorophyll-binding proteins. Black arrows indicate signals tentatively assigned to the $cF_1F_o$ holocomplex and the thylakoid membrane-associated $cF_1$ intermediate. Asterisks indicate non-specific signals. Positions of PSI (I), Cyt $b_6f$/PSII monomers (II), and trimeric LHCII (III) are indicated.

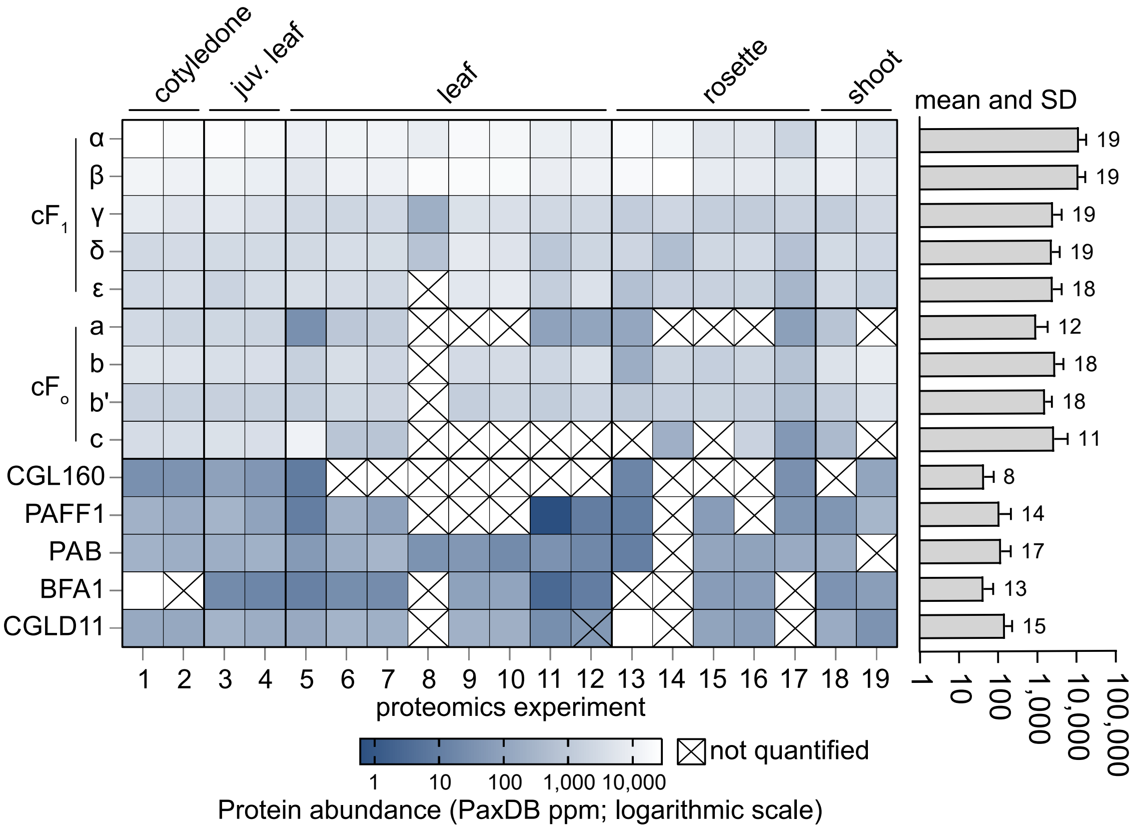


**Supplemental Figure 8. Protein abundance of chloroplast ATP synthase subunits and associated assembly factors from 19 proteomics experiments.**

The heat map shows PaxDB abundance (ppm; logarithmic color scale) for the $cF_1$ subunits α-ε, the $cF_o$ subunits a, b, b′, and c, and CGL160, PAFF1, PAB, BFA1, and CGLD11. Columns represent individual experiments grouped by tissue source: cotyledon, juvenile leaf, leaf, rosette, or shoot. Cross-hatched cells indicate that a protein was not quantified in that experiment. The right panel summarizes mean and standard deviation (SD) across quantified experiments. The numbers beside the bars indicate n, the number of quantified experiments.

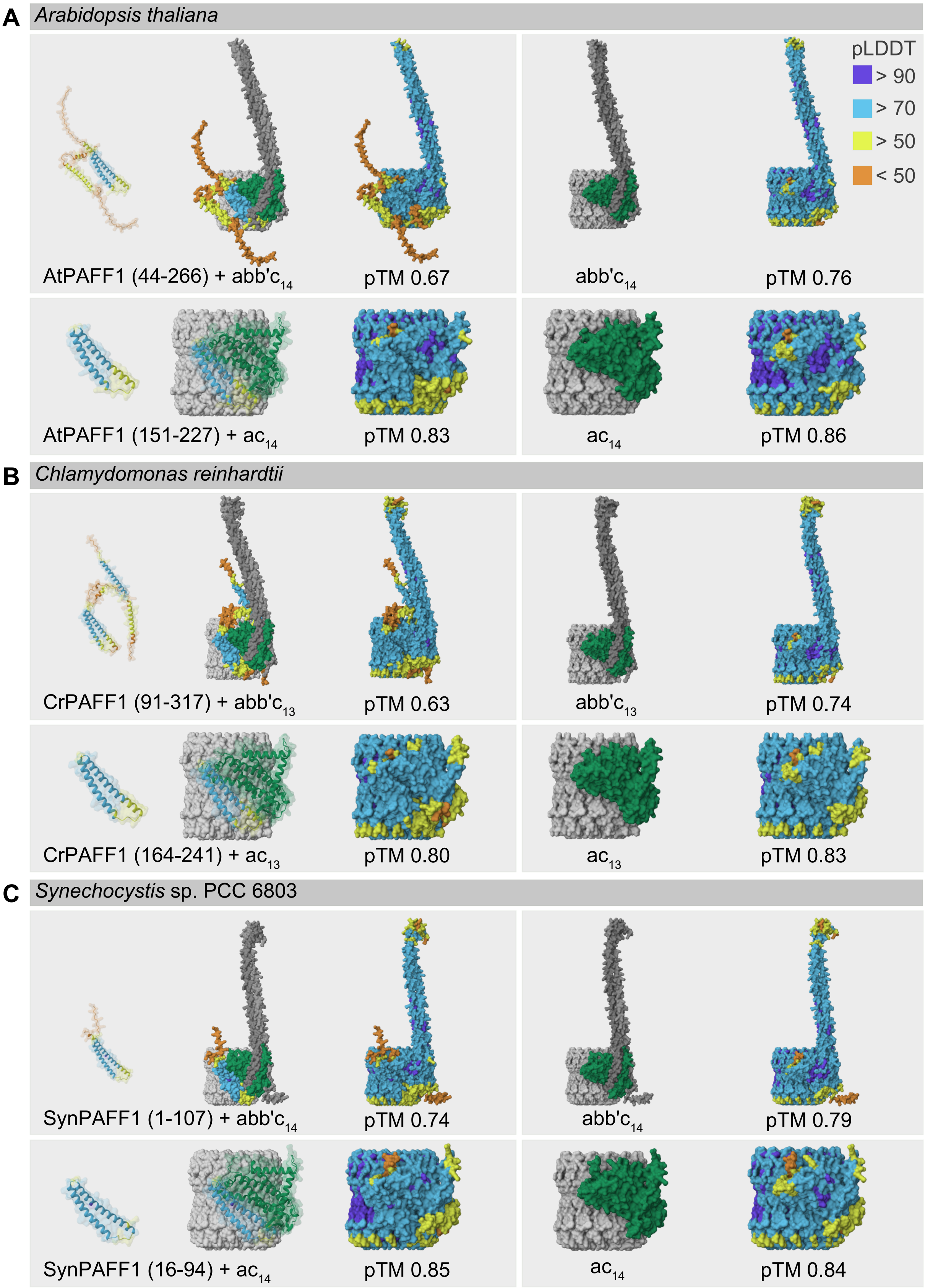


**Supplemental Figure 9. AlphaFold 3 models of PAFF1 with the $F_o$ sector of thylakoid ATP synthase.**

**(A)** *Arabidopsis thaliana*,

**(B)** *Chlamydomonas reinhardtii*, and

**(C)** *Synechocystis* sp. PCC 6803. For each species, the upper row shows PAFF1 modeled with subunits a, b, b′, and the c-ring; the lower row represents the DUF3082 fragment modeled separately with subunit a and the c-ring. Matched predictions without PAFF1 or DUF3082 are displayed on the right. In subunit-colored views, subunit a is green, b and b′ are dark gray, and the c-ring is light gray. The pLDDT color scale indicates local confidence, and pTM values indicate overall model confidence.

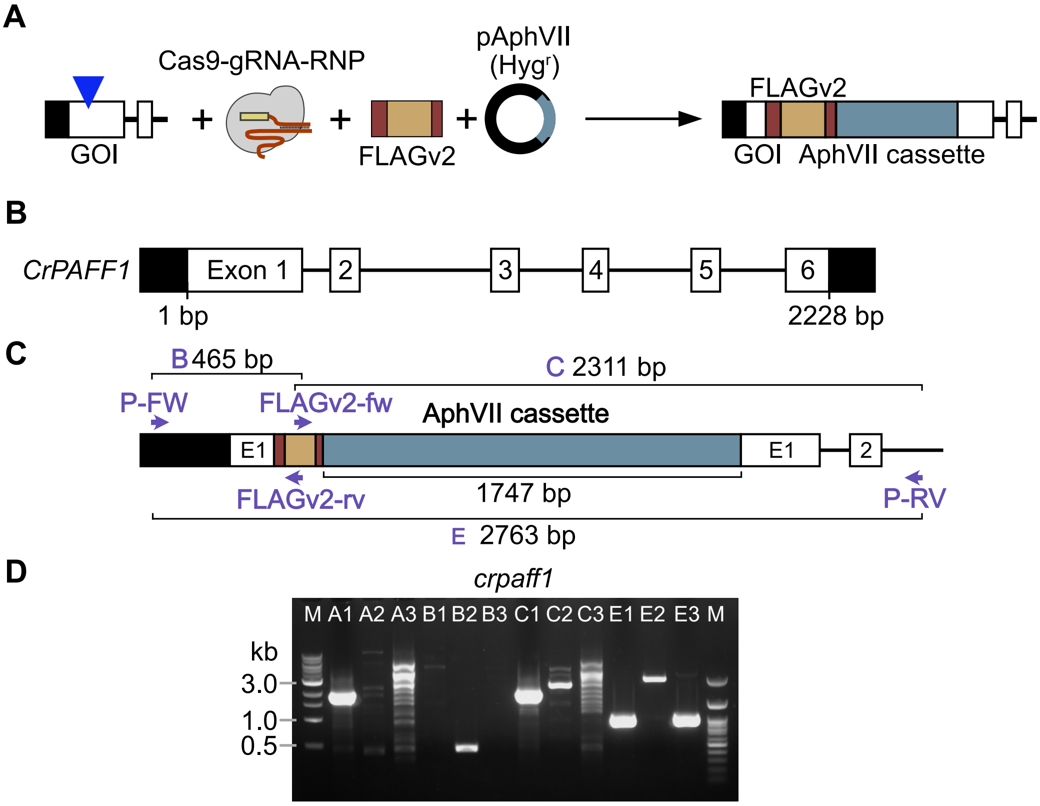


**Supplemental Figure 10. Generation of CRISPR/Cas9 *crpaff1* knockout strains.**

**(A)** Schematic representation of the substrates used for algal transformation. A pre-assembled Cas9-gRNA RNP complex introduces a double-strand break at the GOI near the Cas9 recognition site (blue triangle), enabling integration of the FLAGv2 donor DNA. Fragments of the selection plasmid pAphVII, which confers hygromycin resistance, may also be inserted. FLAGv2 is shown in red and yellow, and inserted pAphVII-derived DNA in gray-blue.

**(B)** Structure of the target gene *CrPAFF1* (*Cre03.g167400*). Exons are shown as numbered white boxes, introns as connecting black lines and UTRs as black rectangles. The schematic is not drawn to scale.

**(C)** Schematic representation of exon 1 of the mutated target gene, showing the confirmed orientation of the integrated FLAGv2 sequence (red/yellow) and the insertion site of plasmid-derived DNA (gray-blue). Purple arrows indicate the target site-flanking primers P-FW and P-RV and the FLAGv2-specific primers FLAGv2-fw and FLAGv2-rv. Letters identify the primer combinations used for screening PCRs, with the corresponding PCR product sizes indicated.

**(D)** Agarose gel analysis of screening PCRs used to identify the *crpaff1* mutants examined in this study. Primer combinations are indicated above the lanes: A, P-FW + FLAGv2-fw; B, P-FW + FLAGv2-rv; C, P-RV + FLAGv2-fw; E, P-FW + P-RV; M, DNA marker. The gel shows two putative *crpaff1* mutants (1 and 2) and a WT control (3). Clone 2 corresponds to the *crpaff1* mutant characterized in this study. Amplification with combinations of target site-flanking and FLAGv2-specific primers (A-C) confirms FLAGv2 integration. Products larger than 1 kb in the locus-specific PCR (E; long-locus PCR) indicate insertion events. Genomic regions from clones yielding FLAGv2-specific products were re-amplified by long-locus PCR and sequenced.

**Supplemental Table 1.** Oligonucleotides used in this study.

| Name | Sequence (5'-3') | Purpose | Exp. |
|---|---|---|---|
| pDONRT201_for | TCGCGTTAACGCTAGCATGGATCTC | sequencing, colony PCR | PAFF1 amiRNA |
| pDONRT201_reverse | GTAACATCAGAGATTTTGAGACAC | colony PCR | PAFF1 amiRNA |
| SAIL_346_F10_LP | CCATTGCTTCTTCTTTCAACG | genotyping *paff1-1* | genotyping |
| SAIL_346_F10_RP | AAAACAGAGGAAGGTCCCATG | genotyping *paff1-1* | genotyping |
| RCE1_FW | CTGTTCACGGAACCCAATTC | qPCR | qPCR |
| RCE1_RV | GGAAAAAGGTCTGACCGACA | qPCR | qPCR |
| Actin1_FW | TGCGACAATGGAACTGGAATG | cDNA check | qPCR |
| Actin1_RV | GGATAGCATGTGGAAGTGCATACC | cDNA check | qPCR |
| c_pDONR207_FW | TCTTCCGACTGAGCCTTT | sequencing | PAFF1 amiRNA |
| LbB1.3 | ATTTTGCCGATTTCGGAAC | T-DNA | genotyping |
| pHEE401E for | TGTCCCAGGATTAGAATGATTAGGC | sequencing, colony PCR | CRISPR/Cas9 KO |
| pHEE401E rev | CCCCAGAAATTGAACGCCGAAGAAC | sequencing, colony PCR | CRISPR/Cas9 KO |
| PAFF1_qPCR_1_FW | TCCCTTACCGTCTCCGTCCAA | PAFF1 qPCR | qPCR |
| PAFF1_qPCR_1_RV | TTCCACCTCCGCCACATCG | PAFF1 qPCR | qPCR |
| PAFF1_qPCR_2_FW | CGCGCCAAAGAGCTGACATT | PAFF1 qPCR | qPCR |
| PAFF1_qPCR_2_RV | CACCAAGAAACGCCTGAGCC | PAFF1 qPCR | qPCR |
| amiRNA GW A | GGGGACAAGTTTGTACAAAAAAGCAGGCTTCCTGCAAGGCGATTAAGTTGGGTAAC | PAFF1 amiRNA 1, 2, 3 | PAFF1 amiRNA |
| amiRNA GW B | GGGGACCACTTTGTACAAGAAAGCTGGGTCTCAGCGGATAACAATTTCACACAGGAAACAG | PAFF1 amiRNA 1, 2, 3 | PAFF1 amiRNA |
| 1_PAFF1_amiRNA I | gaTAGATCTAAATGTCAGCTCATtctctcttttgtattcc | PAFF1 amiRNA 1c | PAFF1 amiRNA |
| 1_PAFF1_amiRNA II | gaATGAGCTGACATTTAGATCTAtcaaagagaatcaatga | PAFF1 amiRNA 1b | PAFF1 amiRNA |
| 1_PAFF1_amiRNAIII | gaATAAGCTGACATTAAGATCTTtcacaggtcgtgatatg | PAFF1 amiRNA 1b | PAFF1 amiRNA |
| 1_PAFF1_amiRNAIV | gaAAGATCTTAATGTCAGCTTATtctacatatatattcct | PAFF1 amiRNA 1a | PAFF1 amiRNA |
| 2_PAFF1_amiRNA I | gaTCAAATGTTGCTAGATAGCAAtctctcttttgtattcc | PAFF1 amiRNA 2c | PAFF1 amiRNA |
| 2_PAFF1_amiRNA II | gaTTGCTATCTAGCAACATTTGAtcaaagagaatcaatga | PAFF1 amiRNA 2b | PAFF1 amiRNA |
| 2_PAFF1_amiRNAIII | gaTTACTATCTAGCATCATTTGTtcacaggtcgtgatatg | PAFF1 amiRNA 2b | PAFF1 amiRNA |
| 2_PAFF1_amiRNAIV | gaACAAATGATGCTAGATAGTAAtctacatatatattcct | PAFF1 amiRNA 2a | PAFF1 amiRNA |
| 3_PAFF1_amiRNA I | gaTTTATGCATAGTTGGCTACAAtctctcttttgtattcc | PAFF1 amiRNA 3c | PAFF1 amiRNA |
| 3_PAFF1_amiRNA II | gaTTGTAGCCAACTATGCATAAAtcaaagagaatcaatga | PAFF1 amiRNA 3b | PAFF1 amiRNA |
| 3_PAFF1_amiRNAIII | gaTTATAGCCAACTAAGCATAATtcacaggtcgtgatatg | PAFF1 amiRNA 3b | PAFF1 amiRNA |
| 3_PAFF1_amiRNAIV | gaATTATGCTTAGTTGGCTATAAtctacatatatattcct | PAFF1 amiRNA 3a | PAFF1 amiRNA |
| CaMV 35S pro_FW | CTATCCTTCGCAAGACCCTTC | sequencing, colony PCR | PAFF1 amiRNA |
| CaMV 35S ter_RV | ATATGCTCAACACATGAGCGA | sequencing, colony PCR | PAFF1 amiRNA |
| amiRNA colony FW | TCCAAATACCGAGTCGCCAA | sequencing | PAFF1 amiRNA |
| amiRNA colony RV | TTGGCGACTCGGTATTTGGA | colony PCR | PAFF1 amiRNA |
| PAFF1CRISPRnew1_f | ATTGCGTTTAGCGCGCCGTCGAA | PAFF1 CRISPR1 | PAFF1 CRISPR |
| PAFF1CRISPRnew1_r | AAACTTCGACGGCGCGCTAAACG | PAFF1 CRISPR1 | PAFF1 CRISPR |
| PAFF1CRISPRnew1vf | CTTTACCAGGATCCGTCCCG | sequencing | PAFF1 CRISPR |
| PAFF1CRISPRnew2_f | ATTGACGACGTAGGAAGCTCAAT | PAFF1 CRISPR2 | PAFF1 CRISPR |
| PAFF1CRISPRnew2_r | AAACATTGAGCTTCCTACGTCGT | PAFF1 CRISPR2 | PAFF1 CRISPR |
| PAFF1CRISPRnew2vf | TAGTGTTGCAGAGCCACCAA | sequencing | PAFF1 CRISPR |
| CaMV Ter FW | AGGGAATTAGGGTTCTTATAGG | sequencing, colony pCR | PAFF1 amiRNA |
| Venus_for | GACCCTGAAGCTGATCTG | sequencing | Chlamy |
| Venus_rev | TTCTGCTGGTAGTGGTCG | sequencing | Chlamy |
| CrPAFF1_CR_vFW | CTGGTCCGGTCTGAGGGATG | sequencing, colony PCR | Chlamy |
| CrPAFF1_CR_vRV | CTTCCCCTCGCCATTTACGC | colony PCR | Chlamy |

| | | | |
| --- | --- | --- | --- |
| FLAGver2check-fw | CCCAAAGCCTGGCCAGGGTC | colony PCR | Chlamy |
| FLAGver2check-rv | CCAGGCTTTGGGGAGGCTTAG | colony PCR | Chlamy |
| mid-up1 | ATGGCCTGTTTCTTAGCCAGGT | determination of mating type | Chlamy |
| mid-low1 | CTACATGTGTTTCTTGACGCTG | determination of mating type | Chlamy |
| fus1-up1 | ATGCCTATCTTTCTCATTCTTGTC | determination of mating type | Chlamy |
| fus1-low1 | GCAAAATACACGTCTGGAAGC | determination of mating type | Chlamy |
| CrPAFF1_FW1 | CTTCCGCCTATTTCGCAAGC | sequencing CrPAFF1 vector | Chlamy |
| CrPAFF1_RV1 | AGCAAAGGTGAGGAAGGAGC | sequencing CrPAFF1 vector | Chlamy |
| CrPAFF1_FW2 | TAGCAAGGGGTGATTGGCAG | sequencing CrPAFF1 vector | Chlamy |
| CrVenus_RV | CTTGTAGTTGCCGTCGTCCT | sequencing CrPAFF1 vector | Chlamy |
| PsaDpro_seq1 | CCAGGGACGATTATGTATCA | sequencing CrPAFF1 vector | Chlamy |
| CrPAFF1_seq2 | CTCCTTCCTCACCTTTGCT | sequencing CrPAFF1 vector | Chlamy |
| CrPAFF1_seq3 | TTCTTCCCCAACACCATC | sequencing CrPAFF1 vector | Chlamy |
| CrPAFF1 1 | TCACAAAACTCGATAATGAG | crRNA1 CrPAFF1 KO | Chlamy CRISPR |
| CrPAFF1 2 | ATGCAAGGACGCTCGTTGCG | crRNA2 CrPAFF1 KO | Chlamy CRISPR |
| Paff1_GW_rev_nostop | GGGGACCACTTTGTACAAGAAAGCTGGGTGATCACCTGA | oePAF eGFP | PAFF1 localization |
| Paff1_GW_for | GGGGACAAGTTTGTACAAAAAAGCAGGCTTCACCATGTT | oe-constructs | PAFF1 localization |
| PAFF_pAMBV4_xba_for | GGTCCTTCTAGACGATGTTATCCGCCGTAAAAGAAATCGC | split ubiquitin | Yeast vector, interaction |
| PAFF_pAMBV4_nco_rev | GGTCCTCCATGGAGATCACCTGAACTTTGATCCTCATTG | split ubiquitin | Yeast vector, interaction |
| PAFF_pADSL_bam_for | GGTCCTGGATCCTTATCCGCCGTAAAAGAAATCGC | split ubiquitin | Yeast vector, interaction |
| PAFF_pADSL_eco_rev | GGTCCTGAATTCCGTTAATCACCTGAACTTTGATCCTCATTG | split ubiquitin | Yeast vector, interaction |
| CGL160_pADSL_bam_for | GGTCCTGGATCCAAAATCATTCTACCCAATAAGAAACCTGAG | split ubiquitin | Yeast vector, interaction |
| CGL160_pADSL_eco_rev | GGTCCTGAATTCCGTTAATCACTGGCCTGTGTGT | split ubiquitin | Yeast vector, interaction |
| atpH_pADSL_eco_rev | GGTCCTGAATTCCGTTAAACAAAAGGATTCGCAAATAAA | split ubiquitin | Yeast vector, interaction |
| atpH_pADSL_bam_for | GGTCCTGGATCCATGAATCCACTGGTTTCTGCTG | split ubiquitin | Yeast vector, interaction |
| atpF_pADSL_eco_rev | GGTCCTGAATTCCGTTAATCAGTTATTTCTTTCATCGTA | split ubiquitin | Yeast vector, interaction |
| atpF_pADSL_bam_for | GGTCCTGGATCCATGAAAAATTTAACCGATTCTTTCGTT | split ubiquitin | Yeast vector, interaction |
| atpI_pADSL_bam_for | GGTCCTGGATCCATGAATGTTTTATCATGTTCCATCAAC | split ubiquitin | Yeast vector, interaction |
| atpI_pADSL_sal_rev | GGTCCTGTCGACGGTTAATGATGACCTTCCATAGACTCA | split ubiquitin | Yeast vector, interaction |
| PAFF_pBT3N_pst_for | GGTCCTCTGCAGGTTATCCGCCGTAAAAGAAATCGC | split ubiquitin | Yeast vector, interaction |
| PAFF_pBT3N_nco_rev | GGTCCTCCATGGTTAATCACCTGAACTTTGATCCTCATT | split ubiquitin | Yeast vector, interaction |

**Supplemental Table 2.** Antibodies used in this study.

| Antibody | Dilution | Supplier | Order No/Peptide for immunization |
|---|---|---|---|
| α-$cF_o$-a | 1:500 | BioGenes | 121-134:C-IIQLPQGELAAPTN |
| α-$cF_o$-b | 1:500 | BioGenes | 52-66:C-LLDNRKQRILNTIR |
| α-$cF_o$-b’ | 1:500 | BioGenes | 122-135:C-KEKLASVKDTSTEV |
| α-$cF_o$-c | 1:10,000 | Agrisera | AS09 591 |
| α-$cF_1$-α | 1:500 | BioGenes | 116-129:C-IDGRGKISASESRL |
| α-$cF_1$-β | 1:5,000 | Agrisera | AS05 085 |
| α-$cF_1$-γ | 1:10,000 | Agrisera | AS08 312 |
| α-$cF_1$-δ | 1:500 | BioGenes | 60-73:C-ADVAKRNDTMELTV |
| α-$cF_1$-ε | 1:500 | BioGenes | 78-91:C-VNDAEKNSDIDPQE |
| α-CGL160 | 1:1,000 | Pineda | $AtCGL160_{29-206}$ |
| α-CGLD11 | 1:1,000 | Pineda | Strep-$AtCGLD11_{79-330}$-$His_{10}$ |
| α-PAFF1 | 1:500 | Pineda | 6×His-$AtPAFF1_{42-151}$ |
| α-PsaA | 1:5,000 | Agrisera | AS06 172 |
| α-PsaC | 1:5,000 | Agrisera | AS10 939 |
| α-PsaD | 1:5,000 | Agrisera | AS09 481 |
| α-PsbB | 1:2,000 | Agrisera | AS04 038 |
| α-PsbC | 1:3,000 | Agrisera | AS11 1787 |
| α-PetA | 1:1,000 | Agrisera | AS20 4377 |
| α-PetB | 1:5,000 | Agrisera | AS18 4169 |
| α-CURT1B | 1:2,000 | Agrisera | AS19 4289 |
| α-CSP41b | 1:1,000 | Rob Sharwood and David Stern | |
| α-GFP | 1:7,500 | Invitrogen | A6455 |
| α-FLAG | 1:1,000 | Sigma-Aldrich | F1804 |
| α-rabbit IgG HRP | 1:50,000 | Sigma-Aldrich | A9169 |
| α-mouse IgG HRP | 1:10,000 | dianova (Jackson ImmunoResearch) | 115-035-062 |

**Supplemental Table 3.** PAFF1 homologs in cyanobacteria, red aglae, diatoms, green algae, and land plants.

| Protein ID / accession | Species | Abbreviation | Protein length (aa) | TP (aa) | DUF3082 interval (aa) |
| --- | --- | --- | --- | --- | --- |
| F4IXH0 | *Arabidopsis thaliana* | AtPAFF1 | 266 | 43 | 151-227 (77) |
| A0A0D3CK04 | *Brassica oleracea* | | 280 | 54 | 165-241 (77) |
| I1LV38 | *Glycine max* | | 277 | 43 | 150-226 (77) |
| XP_004248254.1 | *Solanum lycopersicum* | | 284 | 48 | 161-238 (78) |
| M1BX22 | *Solanum tuberosum* | | 285 | 56 | 161-238 (78) |
| A0A251PM05 | *Prunus persica* | | 287 | 48 | 166-243 (78) |
| A0A2K1YHZ8 | *Populus trichocarpa* | | 286 | 60 | 157-234 (78) |
| A0ABY9DZR2 | *Vitis vinifera* | | 277 | 53 | 149-226 (78) |
| XP_006451766.1 | *Citrus × clementina* | CsPAFF1 | 276 | 49 | 148-225 (78) |
| XP_008363618.1 | *Malus domestica* | MdPAFF1 | 289 | 48 | 163-240 (78) |
| XP_021606491.1 | *Manihot esculenta* | MePAFF1 | 281 | 52 | 155-232 (78) |
| Q6Z0W7 | *Oryza sativa* | | 273 | 43 | 148-225 (78) |
| A0A804PFJ8 | *Zea mays* | ZmPAFF1 | 285 | 40 | 154-230 (77) |
| A0A3B6C3A6 | *Triticum aestivum* | | 281 | 41 | 150-227 (78) |
| A0A8I6WQC3 | *Hordeum vulgare* | | 281 | 41 | 150-227 (78) |
| A0A804KZ26 | *Musa acuminata* | | 287 | 51 | 158-235 (78) |
| A0A6P5EXY9 | *Ananas comosus* | | 314 | 76 | 185-262 (78) |
| XP_002990872.2 | *Selaginella moellendorffii* | | 237 | 42 | 138-212 (75) |
| SlepmRNA12674 | *Selaginella lepidophylla* | | 290 | 86 | 189-264 (76) |
| A0ACC2AF07 | *Diphasiastrum complanatum* | | 343 | 123 | 234-308 (75) |
| Itaiw_v1_scaffold_62_t32183-RA | *Isoetes taiwanensis* | | 262 | 48 | 152-228 (77) |
| A0A8T2UIV7 | *Ceratopteris richardii* | | 297 | 93 | 184-261 (78) |
| A0A9D4USM7 | *Adiantum capillus-veneris* | | 279 | 47 | 168-245 (78) |
| Azfi_s0213.g058262 | *Azolla filiculoides* | | 297 | 65 | 184-260 (77) |
| A9SV52 | *Physcomitrium patens* | PpPAFF1 | 277 | 58 | 171-247 (77) |
| A0A8T0IJS7 | *Ceratodon purpureus* | | 280 | 57 | 174-250 (77) |
| A0ABP0W138 | *Sphagnum jensenii* | | 315 | 102 | 200-276 (77) |
| A0A2R6WTA7 | *Marchantia polymorpha* | | 317 | 107 | 205-282 (78) |
| Mapa_015503 | *Marchantia paleacea* | | 325 | 104 | 213-290 (78) |
| A0ABD3GPJ4 | *Riccia sorocarpa* | | 323 | 113 | 211-289 (79) |
| A0A2K3DWT8 | *Chlamydomonas reinhardtii* | CrPAFF1 | 317 | 90 | 164-241 (78) |
| D8UBJ0 | *Volvox carteri* | | 325 | 83 | 158-235 (78) |
| A0A0D2L4T9 | *Monoraphidium neglectum* | | 243 | 20 | 95-171 (77) |
| I0YRS2 | *Coccomyxa subellipsoidea* | | 232 | 57 | 124-201 (78) |
| A0A2P6TBZ7 | *Chlorella sorokiniana* | | 257 | 20 | 108-188 (81) |
| B7FQI1 | *Phaeodactylum tricornutum* | | 268 | 46 | 144-221 (78) |
| B8BRF8 | *Thalassiosira pseudonana* | | 281 | 57 | 160-237 (78) |
| M1VMD5 | *Cyanidioschyzon merolae* | | 254 | 47 | 152-229 (78) |
| Q55125 | *Synechocystis* sp. PCC 6803 | SynPAFF1 | 107 | 0 | 16-94 (79) |
| Q31RZ2 | *Synechococcus elongatus* | | 107 | 0 | 19-97 (79) |
| Q7V7W2 | *Prochlorococcus marinus* | | 117 | 0 | 30-107 (78) |
| Q8DHV3 | *Thermosynechococcus vestitus* | | 97 | 0 | 9-87 (79) |
| B2J0A4 | *Nostoc punctiforme* | | 109 | 0 | 19-97 (79) |
| MBD2262088.1 | *Anabaena* sp. FACHB-709 | AsPAFF1 | 105 | 0 | 16-95 (80) |
